# Compositional de-confounding reveals a constitutive MMP2hi fibroblast matrix programme in load-bearing connective tissues with disease-specific intra-programme ECM remodelling

**DOI:** 10.64898/2026.11.25.769121

**Authors:** Suting Li, Bingshu Li, Zhi Wang, Jie Min, Songming He

## Abstract

**Background:** The mechanical competence of load-bearing connective tissue is vested in its fibroblast-secreted extracellular matrix (ECM), and *MMP2*-anchored turnover sits where basement-membrane remodelling meets interstitial collagen degradation. Fibroblast-activation studies in pelvic organ prolapse (POP) are contradictory: expansion of *MMP2*-marked subsets, broad ECM-module activation, reduced matrix production in vitro, and mutually exclusive mechanical overload and underload models have all been reported. Whether such shifts reflect genuine remodelling of the fibroblast matrix programme or composition-driven artefact is unresolved.

**Methods:** We integrated eleven public GEO series plus the GTEx V8 cross-tissue reference across single-cell, spatial, bulk and microarray scales, including 12 within-patient pairs and a 16-versus-5 case-control cohort. A frozen 100-gene MMP2hi matrix programme was scored by rank-based UCell with permutation and random-signature controls within a four-scale confounding framework, and matrix-programme excess was estimated after residualisation against a generic fibroblast identity reference.

**Results:** Apparent MMP2hi upregulation in POP (raw +0.248, p = 0.0006) was abolished after adjustment for generic fibroblast identity (+0.011, p = 0.46). No induction occurred at mechanically altered sites in 12 within-patient pairs (−0.112, p = 0.42); per-pair identity-excess was −0.070 (Wilcoxon p = 0.021), opposite in direction to activation. GTEx load-bearing enrichment (+0.945) was explained by fibroblast content (excess +0.029; CI upper bound +0.084 partially exceeds ε = 0.05), whereas in-vitro stretch displaced cells along the identity axis without excess (−0.012). Point estimates fell within ε = 0.05 in five of six systems; formal TOST equivalence held only for dilated cardiomyopathy (+0.029, p = 0.011), with GSE151192 marginal (p = 0.053) and GSE53868 the sole out-of-band observation. Within the stable programme, ECM gene usage was reallocated: structural matrix genes rose (*COL3A1* +1.51, *LUM* +1.63, *SPARC* +1.20) while soluble signalling and regulatory genes fell (*APOD* −1.86, *IGFBP6* −1.53, *SFRP4* −1.37), the upregulated module being enriched for collagen-fibril organisation (adjusted p = 5.6 × 10⁻¹¹) despite no individual gene reaching FDR significance.

**Conclusions:** MMP2hi is a constitutive matrix programme of stromal fibroblasts, not a mechanically responsive or disease-inducible state programme. Degeneration does not switch the programme on; it reallocates ECM gene usage inside an invariant identity backbone. Separating stromal-cell abundance from transcriptional state resolves the conflicting matrix literature and provides a reusable de-confounding rule for ECM and stromal-signature studies.

## Introduction

Pelvic organ prolapse (POP) affects up to 50% of parous women and is characterised by structural failure of the pelvic-floor connective tissues. Fibroblast-centred models of POP pathogenesis have proliferated, but their conclusions conflict: single-nucleus and single-cell studies variously report expansion of *MMP2⁺* fibroblast subsets [1], broad ECM-module activation, or — in vitro — *reduced* matrix production and MMP-2 output from prolapsed-site fibroblasts [2]. Mechanistic narratives are similarly split between mechanical *overload* (TGF-β/Smad, RhoA/ROCK activation) [3] and mechanical underload (attenuated nuclear YAP/TAZ signalling) [4] models, published contemporaneously without resolution.

The structural and mechanical competence of load-bearing connective tissue is vested in its extracellular matrix: collagen-fibril organisation, proteoglycan composition and basement-membrane integrity determine how load is distributed across the pelvic floor, the ventricular wall and the intestinal wall. Fibroblasts are the principal architects of this matrix, and *MMP2*-anchored turnover sits at the interface between basement-membrane remodelling and interstitial matrix degradation. Whether mechanical load switches the fibroblast matrix programme, expands the number of matrix-producing cells, or reweights ECM gene usage within an otherwise stable programme is therefore a matrix-biology question before it is a statistical one.

*MMP2* is a gelatinase whose canonical substrates are type IV collagen and denatured interstitial collagen, positioning it at the interface of basement-membrane turnover and stromal matrix remodelling. Prolapsed-site fibroblasts have been reported to produce less MMP-2 protein in vitro [2], whereas single-nucleus profiling reports expansion of an *MMP2*-marked fibroblast subset in tissue [1] — a discrepancy that mirrors the wider literature. A further ambiguity is intrinsic to the measurement: tissue-level *MMP2* abundance can rise either from a larger fraction of *MMP2*-positive fibroblasts or from higher *MMP2* expression per fibroblast, and neither bulk comparisons nor pseudobulk summaries can separate these two possibilities. Any claim of “*MMP2* activation” in fibrotic tissue therefore requires a compositional reference against which excess can be judged.

Here, **identity-excess constraint** denotes an empirical quantitative regularity observed across the pre-specified dataset panel, not an exception-free biological law; systems in which it fails are reported as prominently as those in which it holds. Our a priori hypothesis was that higher mechanical load would associate with elevated *MMP2*hi programme activity in connective-tissue fibrosis; the analysis separates genuine programme-level shifts from differences driven by fibroblast proportion. We focus on the *MMP2*-high programme, selected for its matrix-remodelling and putative mechano-responsive properties, rather than resolving all fibroblast subpopulations.

Using a frozen 100-gene *MMP2*-high (*MMP2*hi) fibroblast matrix programme — a stromal transcriptional state identified from discovery scRNA-seq of postmenopausal vaginal wall [5] — we reasoned that much of this discordance is statistical rather than biological: signature read-outs are coupled to stromal-cell quantity at every measurement scale — spatial bins, single cells, bulk tissue and whole organs [6–8] — and apparent differences can arise from composition and method-dependent artefacts rather than transcriptional change. We tested this explanation across eleven public GEO series plus the GTEx V8 reference, spanning four scales, including the two designs that most decisively separate abundance from state: a 12-patient within-person paired microarray cohort and the population-scale GTEx V8 multi-tissue reference [9,10]. The evidence resolves into a binary model of fibroblast transcriptional adaptation — basal matrix identity programmes vs intra-programme ECM functional remodelling — in which disease rebalances ECM gene use inside an invariant identity backbone rather than switching stromal cell states; the analyses below test this model across scales and disease contexts.

## Results

### Results 1 — Within-patient paired transcriptomics (GSE53868) negates MMP2hi induction at mechanically altered prolapsed sites

GSE53868 provides the cleanest available design for isolating the effect of local tissue position from inter-individual variation: 12 patients, each contributing one prolapsed-site and one non-prolapsed (precervical) sample, profiled on the same Agilent 4×44K platform. We scored the frozen *MMP2*hi programme (94 of 100 probe-mapped genes) in each sample and computed within-patient differences.

The mean paired difference was **−0.112** (median −0.092), with 5 of 12 pairs positive and 7 negative; the Wilcoxon signed-rank test gave ***p* = 0.42** (Figure 1A); at n = 12 on a bulk microarray platform this is a suggestive observation, not a definitive test. The *MMP2*hi programme is therefore **not induced** at the site experiencing altered pelvic mechanical load. The generic fibroblast signature behaved identically (mean Δ = −0.042, six positive vs six negative pairs, *p* = 0.79), confirming that stromal identity itself is position-invariant within a patient.

**Figure 1.**
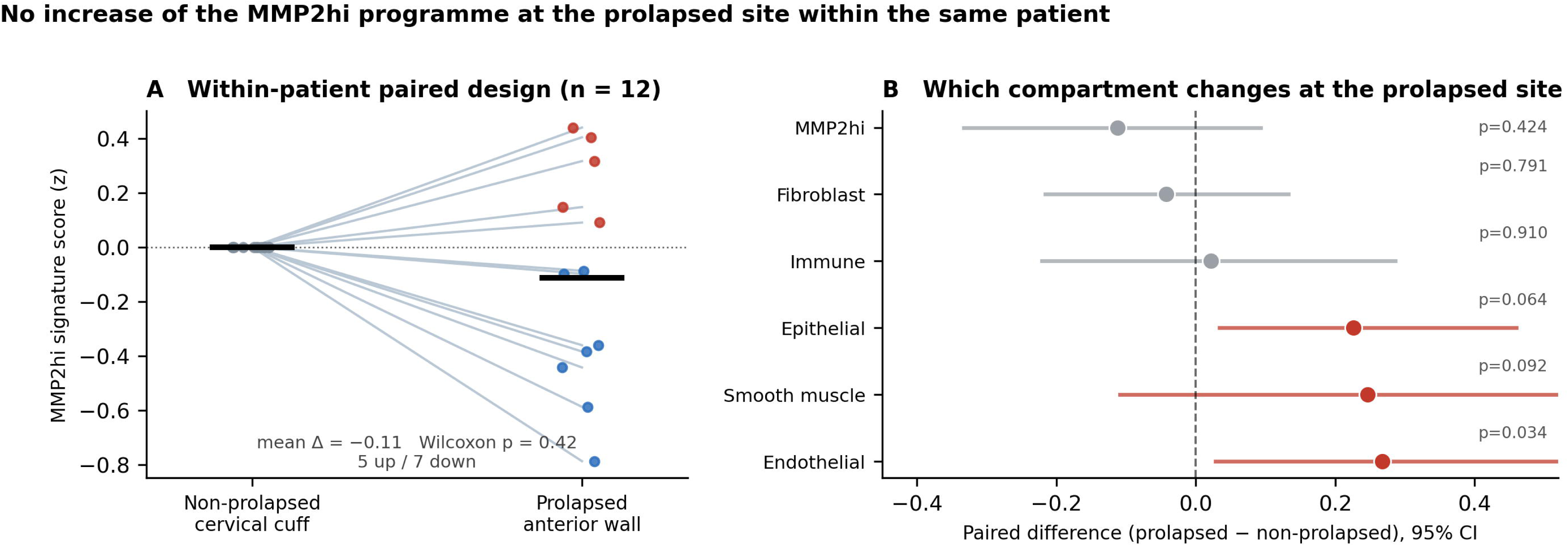
GSE53868 within-patient paired vaginal-wall bulk microarray. (A) Paired dot-and-slope plot of MMP2hi and generic fibroblast scores across 12 patient pairs. (B) Paired compartment-level score differences with Wilcoxon p-values. Donor-level means are overlaid as independent biological replicates.

The same samples were not globally static: **endothelial** scores rose at nominal significance (mean Δ = +0.267, 10 of 12 pairs, *p* = 0.034; not significant after Benjamini–Hochberg correction across the five compartment tests), with epithelial (+0.226, *p* = 0.064) and smooth-muscle (+0.247, *p* = 0.092) trending upward (Figure 1B). This dissociation — non-stromal compartments remodelling while the stromal programme is stationary — demonstrates that the assay detects compartmental shifts, and that the null result for *MMP2*hi reflects genuine programme invariance rather than insensitivity. The directional trend toward lower *MMP2*hi in prolapsed tissue is qualitatively consistent with the underloaded-fibroblast hypothesis (and with the 2014 in-vitro observation of reduced MMP-2 production by prolapsed-site fibroblasts [2]), but the primary conclusion does not rest on direction: **no statistically significant induction occurs**, which argues against overload-driven up-regulation models for this programme.

### Results 2 — Independent POP cohorts: net-zero MMP2hi change after stromal-identity adjustment, with intra-programme remodelling

#### GSE151192 (16 POP vs 5 controls, vaginal wall scRNA-seq; age-matched 55–86 vs 51–86)

Unadjusted, the *MMP2*hi programme showed a dramatic apparent expansion: control mean frac_hi 0.048 vs POP 0.297 (Δ = +0.248, donor-level permutation *p* = 0.0006, Cohen’s d = 3.0); mean-based scoring concordant (+0.261, *p* = 0.0011); 5/5 controls below 0.12 and 16/16 POP above 0.13 — complete separation (Figure 2A, grey).

**Figure 2.**
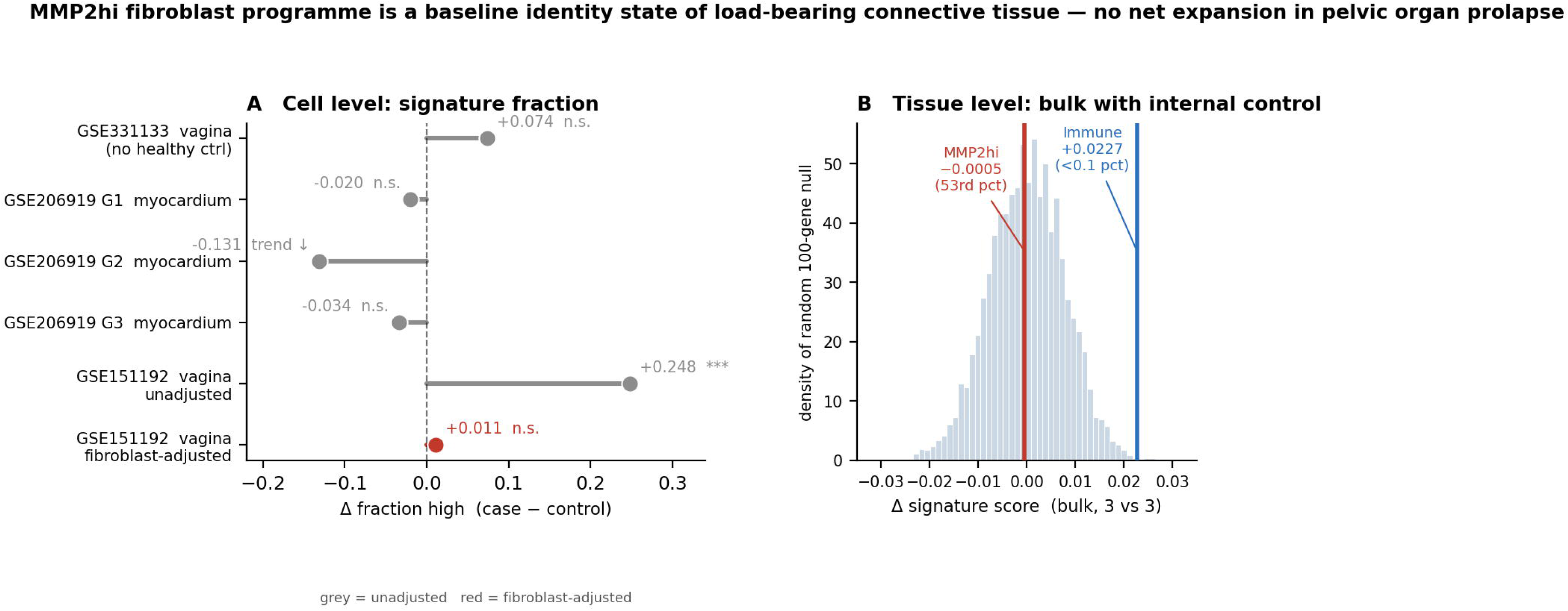
MMP2hi signature before and after fibroblast-identity adjustment. (A) Cell-level forest plot of MMP2hi-high fraction differences (case − control), before (grey) and after (red) identity adjustment, across single-cell cohorts. (B) GSE347715 bulk tissue: MMP2hi and immune-signature deltas against the random-signature null distribution. Panel A reports a UCell fraction delta; panel B reports a bulk rank-percentile score delta; the two scales are not commensurable.

Three independent checks dismantled this result:

1. Not a global batch artefact. Six expression-matched random signatures were all negative (Δ −0.060 to −0.161); QC metrics differed <10% with overlapping ranges, and a depth/batch shift would have lifted the random signatures too.
2. Stromal identity, not programme induction. The generic fibroblast signature rose in lockstep (Δ = +0.231, p = 0.0008; donor-level r = 0.984; 56/100 shared genes).
3. Adjustment abolishes the effect. Donor-level residualisation against the identity signature reduced the MMP2hi effect from +0.248 to +0.011 (p = 0.46) (Figure 2A, red). The 44-gene de-overlapped variant (100-gene set minus the 56 shared genes; excluding a pseudo-zero excess attributable to shared genes) remained nominally positive (+0.203), but its members (*DPT*, *COL5A1*, *SFRP2*, *THY1*, *PDGFRB*…) are themselves abundance-linked, so gene-level de-overlap does not remove identity confounding. At donor level, de-overlapping left excess at +0.013 (permutation p = 0.582; BCa 95% CI −0.017 to +0.070): near-zero excess survives both de-overlap and residualisation (Table S2).

Notably, the single-gene definition used by the AJOG 2026 study [1] did not replicate here: *MMP2* (*p* = 0.13), *COL1A1* (*p* = 0.62), *POSTN* (*p* = 0.79) and *IL6ST* (*p* = 0.10) were all non-significant in this larger, age-matched cohort.

#### GSE347715 (vaginal-wall bulk RNA-seq, 3 POP vs 3 controls)

Small-n bulk scoring is vulnerable to normalisation artefacts, so we used sample-within rank-percentile scoring (a gene-wise z-score variant produced a spurious +0.245 offset under the Σz = 0 constraint; the rank-method random-signature null was −0.0001 ± 0.0077). On this calibrated scale, *MMP2*hi sat at the null centre (Δ **= −0.0005, null percentile 0.53**), whereas the internal positive-control **immune** signature rose ≈3 null sd above it (Δ = +0.0227, >99.9% of nulls) (Figure 2B): the pipeline detects real signal, but *MMP2*hi does not move. Direction-consistency against the 38,466-gene background confirmed this: 40/100 *MMP2*hi genes were up (vs 57.4% background up-rate; binomial *p* = 5 × 10□ □), with median log2FC −0.125 vs background +0.013 (Mann-Whitney *p* = 5 × 10□ □) — the programme is marginally down at tissue level if anything. The four-marker AJOG set showed no significant shift in this cohort.

#### Intra-programme remodelling

Net programme stability conceals gene-level reorganisation — the disease-associated face of the binary model: within *MMP2*hi, *COL3A1* (+1.51), *LUM* (+1.63) and *SPARC* (+1.20) rose, while *APOD* (−1.86), *IGFBP6* (−1.53), *SFRP4* (−1.37) and *SERPINF1* (−0.98) fell (Figure 4). The direction is functionally coherent: structural ECM components gain while soluble signalling and regulatory factors are lost, so published “ECM-module upregulation” and our “programme net-zero” are both correct at different granularities. Gene-set enrichment on the divergent subsets (29 up, 43 down; Figure 5B; Supplementary Figure S5) showed the upregulated module enriched for collagen fibril organisation (GO:0030199, adjusted p = 5.6 × 10⁻¹¹) and extracellular matrix organisation (adjusted *p* = 3.9 × 10□¹□), and the downregulated module for negative regulation of cell proliferation and complement/soluble immune-paracrine signalling (adjusted *p* ≤ 1.2 × 10⁻³). Intra-programme remodelling thus reallocates the transcriptional budget from soluble signalling toward structural reinforcement while the basal identity backbone remains intact: disease remodels *inside* the programme, not its aggregate state.

### Results 3 — A four-scale framework of compositional and technical confounding: artefacts recur at spatial, single-cell, bulk and cross-tissue levels

Across the project, the same statistical structure was observed four times, at four resolutions (Figure 3). In each case a signature-level “difference” tracked the local *quantity of stromal material* and collapsed when composition was modelled:

**Figure 3.**
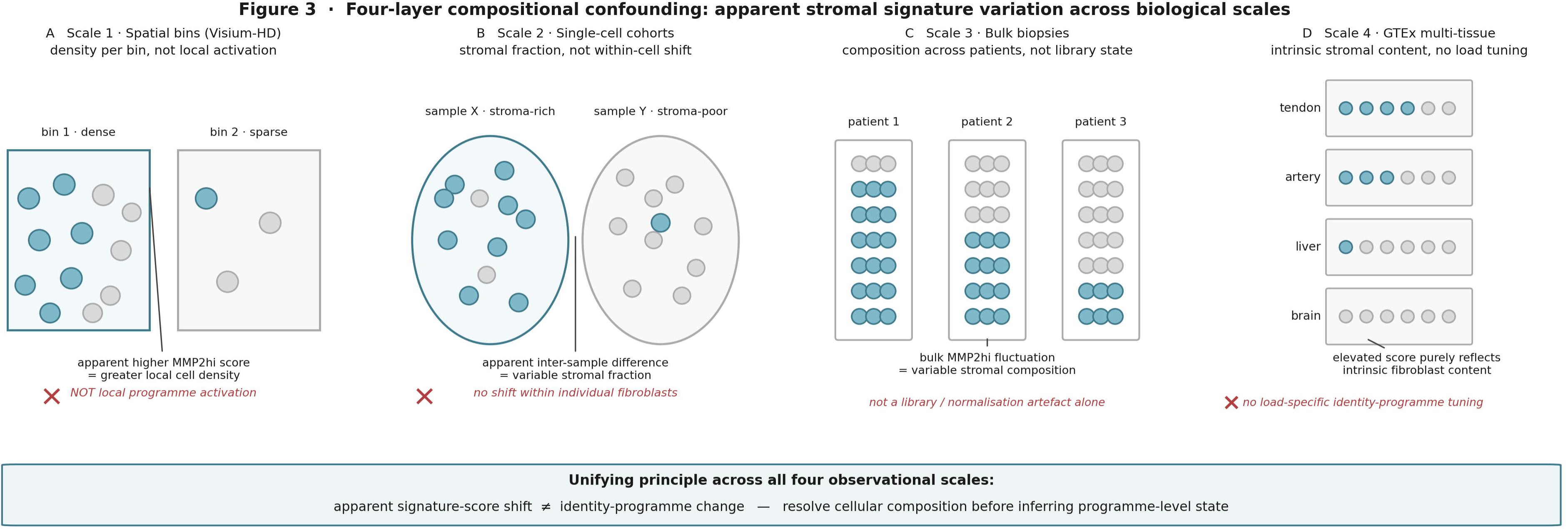
Four-scale compositional confounding framework (conceptual schematic; no empirical data plotted). (A) Visium-HD spatial bins: apparent differences track local bin density rather than programme activation. (B) Single-cell cohorts: apparent shifts reflect stromal-fraction drift. (C) Bulk biopsies: shifts arise from normalisation geometry and library composition. (D) GTEx multi-tissue profiles: elevated raw scores reflect intrinsic tissue fibroblast content rather than load-specific tuning. Banner: an apparent signature-score shift is not an identity-programme change; composition must be resolved before inferring a cell-state alteration.

**Figure 4.**
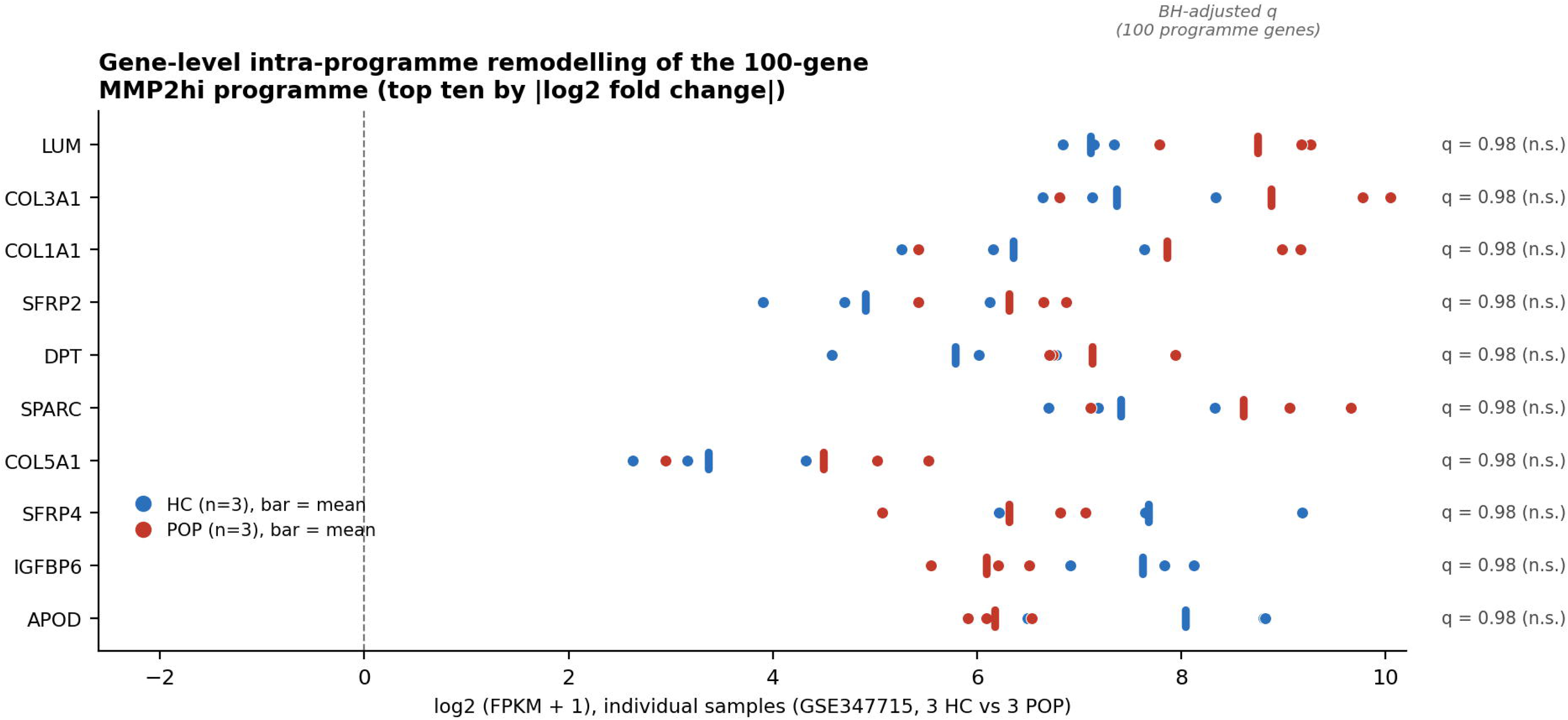
Gene-level intra-programme remodelling in bulk POP (GSE347715; 3 controls, 3 POP). Top ten MMP2hi-programme genes ranked by absolute log2 fold-change; points show individual samples (log2[FPKM + 1]) and thick bars group means. Benjamini–Hochberg adjusted q-values for the full 100-gene programme are shown at right. No gene reached q < 0.05; remodelling is programme-level rather than driven by strong single-gene effects.

| **Scale** | **Apparent signal** | **Confounder** | **Control** | **Post-control result** |
|---|---|---|---|---|
| **Spatial bin (Visium-HD, 16 µm, GSE331133)** | *MMP2*hi × mechano-module bivariate Moran’s I = +0.239 (p = 0.002) | Local UMI density / bin depth | Expression-and-detection-matched random signatures; density residualisation | I → −0.041/−0.095, empirical p = 0.96; local-density CV of the real signature below random-signature controls (fold 0.86–0.93) |
| **Single cell (GSE151192)** | Δ = +0.248, d = 3.0 | Stromal-cell fraction | Cell-type-signature residualisation (donor level) | Δ = +0.011, p = 0.46 |
| **Bulk tissue (GSE347715; method level)** | Σz-constrained z-scores inflate signatures by +0.245 (≈3 sd) | Library composition / normalisation geometry | Sample-within rank-percentile scoring | Null centred (−0.0001 ± 0.0077) |
| **Cross-tissue (GTEx V8, 54 tissues)** | *MMP2*hi enriched in load-bearing tissues, Δ = +0.945, p = 5.5 × 10□□ | Tissue stromal content | Identity-excess: *MMP2*hi − generic fibroblast | Excess Δ = +0.029, p = 0.27 (rank-percentile variant +0.005, p = 0.057) |

The GTEx analysis deserves emphasis (Supplementary Figure S1). Of 54 tissues, 12 were load-bearing (arteries, heart, skeletal muscle, skin, bladder, vagina, colon), 29 low-load (liver, kidney, blood, brain regions, endocrine and reproductive glands), and 13 excluded a priori [9]. Raw *MMP2*hi separated groups at *p* = 5.5 × 10□ □(1,000-random-signature null percentile 0.000), and the generic fibroblast signature was indistinguishable (+0.917 vs +0.945). The identity-excess statistic — the only component able to indicate load-specific regulation beyond abundance — yielded +0.029 (*p* = 0.27; 95% CI −0.027 to +0.084, partially crossing ε = 0.05; Table S2). Anchor checks validated the pipeline (immune top tissues: whole blood, spleen, lung; vagina 12th of 54; cultured fibroblasts 10th). **Bulk-derived enrichment therefore cannot be read as tissue-specific programme activity without composition control.**

### Results 4 — Cross-cohort and cross-tissue validation: the MMP2hi programme exists constitutively in stromal cells of multiple load-bearing connective tissues

*(Supplementary Figures S2, S3)*

The programme was detected at constitutive levels in stromal cells of every load-bearing tissue examined: postmenopausal vaginal wall (GSE331133, 7,026 stromal cells; q75-gated fraction 0.03–0.50 across donors), uterosacral ligament (GSE250414; stromal means 0.38–0.59 across four donors, including the sole control), myocardium (GSE145154; 8,674 stromal nuclei after argmax gating), fibrotic bowel (GSE275145 strictures), rhesus macaque myocardium (GSE206919, 71,045 cells), ACL synovium, Achilles tendon progenitors and OA/healthy synovium. In GSE250414 (3 POP vs 1 control), per-donor *MMP2*hi correlated with the generic fibroblast score at r = 0.93–0.96 (Supplementary Figure S2), matching the identity coupling elsewhere; with a single control donor this cohort is descriptive only, establishing **presence** in a fourth load-bearing pelvic tissue, not group inference. Together with Results 1–3, the loop closes: the programme is *present wherever stromal cells occur*, is *not induced by altered load* (paired design), is *not expanded in disease* (case-control after adjustment), and is *not enriched beyond stromal abundance across organs* (GTEx).

## Discussion

### The binary model: basal identity programmes vs intra-programme functional remodelling

Fibroblast transcriptional adaptation can be parsed into two modes: basal identity programmes and intra-programme functional remodelling. Much POP controversy rests on the implicit assumption that any fibroblast-associated expression change means expansion, activation or switching of a stromal subtype; our multi-scale, multi-cohort evidence challenges this default. *MMP2*hi is a constitutive basal identity programme: it remains stable under altered loading in within-patient pairs, unchanged by POP after composition adjustment, and varies across tissues in proportion to fibroblast abundance rather than load-specific tuning. While the identity programme is invariant, coordinated intra-programme remodelling is detectable: structural ECM genes (collagens, matrix proteoglycans) rise, while soluble signalling and regulatory factors fall. POP adaptation therefore does not switch identity on or off; it rebalances gene function within an established backbone.

This distinction reconciles incompatible prior reports. Activation reports often captured fragments of this structural-gene upregulation and attributed it to global induction; under-load studies emphasise reduced stromal signalling — consistent with our down-regulated secreted regulators — but read it as suppression of an entire state programme. TGF-β/RhoA overload models carry the same risk of conflating isolated ECM gene changes with wholesale switching. Our framework unifies these observations: structural ECM gain and signalling loss coexist as facets of intra-programme remodelling, while the underlying identity programme remains stable.

This binary model can be framed as two-tier homeostasis: a basal identity tier that resists disease, mechanical perturbation and inter-tissue variation after compositional correction, and a lower remodelling tier that adapts by rebalancing structural-ECM and soluble-signalling gene expression. This hierarchy accounts for why connective tissue retains lineage-level identity while displaying highly plastic pathological phenotypes.

Beyond POP, this conceptual distinction carries broad implications for stromal signature analysis across connective tissue mechanobiology. Any fibroblast signature should first be tested for composition-driven confounding at spatial, single-cell, bulk and cross-tissue scales before attributing score shifts to genuine programme-level state change. Failure to separate variation in stromal cell abundance from intra-programme gene modulation will continue generating contradictory biological models.

Seen from matrix biology, the findings relocate where the disease signal sits. The MMP2hi programme describes a matrix-turnover capacity that load-bearing connective tissue carries constitutively; its score reports how much fibroblast-derived matrix machinery a specimen contains, not whether that machinery has been switched on. What disease changes is the internal composition of the programme — collagen-fibril and proteoglycan genes gain share, secreted regulators lose it — so ECM synthesis is re-budgeted without any change in the identity of the cell doing the synthesising. Matrix-level properties such as fibril organisation, cross-linking and stiffness may therefore diverge substantially between specimens that are indistinguishable at the level of programme identity; conversely, an unchanged programme score cannot be read as an unchanged matrix.

Collectively, these results form a ladder of compositional disguise: at spatial-bin level, local density mimics activation; at single-cell level, subpopulation drift mimics expansion; at bulk-cohort level, between-donor sampling mimics regulation; at cross-tissue level, intrinsic stromal content mimics adaptation; in dissociated culture, released niche confinement permits genuine off-axis shifts; across diseases, fibrosis itself reshapes the mixture. At each rung the artefact is harder to distinguish from regulation; studies stopping at different rungs reached contradictory conclusions. This hierarchy serves as a reusable QC checklist for stromal-signature interpretation, not a POP-specific remedy.

These findings also reframe the molecular nature of POP. POP lacks the transcriptomic signature of activation, programme switching or mechanical state transformation; it is consistent with structural matrix maladaptation driven by fixed intra-programme remodelling — a durable gene-level shift toward structural matrix production, without state transformation. This model offers a testable explanation for POP’s clinical irreversibility and limited response to signalling-directed treatment: if stromal cells are not activated, pathway inhibition has no programmatic target, and completed matrix remodelling is not reversed by restoring signalling balance. Longitudinal or interventional cohorts are needed for direct evaluation.

The paradigm predicts that divergent fibroblast behaviours across connective-tissue diseases — mechanical degeneration in POP, overload in OA, fibrotic activation in systemic sclerosis — reflect divergent intra-programme remodelling on a shared backbone rather than alternative identity states. Crohn’s stricturing disease (GSE275145 [11]; single donor across strictured mesentery, adjacent bowel wall and normal mesentery) provides a first test. With the identical frozen pipeline, raw and identity scores moved near-lockstep across regions (pooled r = 0.987, slope 1.02), and strictured-normal excess was negligible (Δ = −0.014; raw −0.038, identity −0.024): no excess elevation accompanied disease despite gross matrix remodelling.

Remodelling direction was disease-specific: the structural-ECM module was lower in strictured than in normal mesentery (Δ = −0.107), opposite to the structural up-shift in POP, whereas the soluble-modulator module was flat (Δ = −0.004).

A second multi-donor test used DCM myocardium (GSE145154 [12]; 12 libraries from six CD45⁻ ventricular fractions, 8,674 stromal nuclei after gating; the six ICM libraries are a descriptive sensitivity row in Table S2). Raw and identity scores were again near-collinear (r = 0.971, slope 1.01). The q75-gated *MMP2*hi-high fraction tripled (0.151 → 0.415), yet excess was small and, at library level, significant but inside the band (Δ = +0.029; Welch 95% CI +0.013 to +0.045; TOST ε = 0.05, *p* = 0.011). Structurally, the ECM module shifted in the POP direction (+0.053); the soluble-modulator module was flat (+0.007). Per-donor absolute excess was negative in all six donors (Methods distinguishes the two metrics).

Across these two native fibrotic systems, large raw shifts mapped onto the identity axis while residual excess stayed in band; remodelling direction was disease-specific (three patterns across two organs). These observations are compatible with the constraint, but with donor-level limits: Crohn’s is a single donor and the DCM control arm a single non-failing donor. Formal multi-donor testing in OA and systemic sclerosis awaits dedicated composition-corrected cohorts (their raw matrices were not retained locally).

Injury is a further cross-disease confounder. Several included systems — tendon progenitors under ex-vivo stretch, ACL synovium and OA joint synovium — are post-traumatic or injury-adjacent rather than chronic degenerative fibrosis, and injury-repair signalling activates MMP-dependent remodelling independent of sustained tension. The constraint is robust to this ambiguity because it is defined within a specimen rather than across injury categories, but a positive excess in such cohorts cannot be attributed to load alone; the same caution applies to any mechanical reading of the three-tier stratification.

Taken together across six independent systems — native POP cohorts, intra-patient paired pelvic tissue, GTEx multi-organ reference, ex-vivo tendon-progenitor stretch, Crohn’s stricturing fibrosis and DCM myocardial remodelling — excess remains recurrently near zero, the pattern we term the identity-excess constraint (Table S1). Point estimates fell within the ε = 0.05 band for five of six systems; formal equivalence was demonstrated only for DCM, where excess was significant yet fully in band (+0.029, TOST *p* = 0.011; Table S2). GSE53868 is the sole out-of-band point estimate (−0.070, opposite sign to activation); GSE151192 was marginal (TOST *p* = 0.053); the GTEx estimate (+0.029) lay in band though its CI upper bound (+0.084) crossed ε; Crohn and stretch are descriptive only. Apparent *MMP2*hi shifts are almost entirely recapitulated by co-variation along the conserved identity axis; apart from DCM, residual offsets are small and opposite to activation. Constraint magnitude is also robust to dynamic range: across the five non-microarray systems, excess spans −0.014 to +0.029 despite raw *MMP2*hi variation exceeding 0.9 units across scoring scales (Table S1) — a dynamic-range observation, not a second equivalence criterion. The out-of-band cohort is bulk microarray, opposite in sign and suggestive only (n = 12; CI −0.150 to +0.010; TOST non-equivalent). The constraint thus reflects a ceiling on off-axis variation, not a compressed signature range.

The constraint describes invariance of the basal identity programme [13], not a fixed functional output. On this backbone, intra-programme remodelling proceeds disease-specifically (Supplementary Figure S6): POP reinforces structural-ECM genes and represses soluble signalling; DCM drives isolated structural-ECM up-regulation; Crohn’s stricture shows structural-ECM down-regulation. This direction spectrum refines P5 rather than rejecting the model. The POP-derived UP29/DN43 modules are hypothesis-generating: defined on POP bulk DE at n = 3 per group, with no FDR-significant individual gene. One scope point is explicit: UP29/DN43 derive from POP DE, so the POP quadrant position is a definitional anchor, not an independent test; Crohn’s and DCM, whose modules were frozen independently of their own DE, are the genuine out-of-sample tests.

The constraint resolves the long-standing conflict between competing mechanobiological models of POP and broader connective-tissue fibrosis. Prior works read raw shifts as direct evidence for mechanical activation or suppression of the fibroblast state, without separating identity-axis drift from genuine remodelling. Our multi-layer analysis shows many reported “fibroblast activation” signals are compositional artefacts from shifts in the relative abundance of cells along the constitutive identity axis.

### Re-evaluation of recent single-nucleus findings in pelvic organ prolapse (AJOG, 2026)

The reported elevation of *MMP2*-marked fibroblast subsets (AJOG 2026 [1]; 6 vs 3 snRNA-seq) did not replicate with its four core markers (*MMP2*, *COL1A1*, *POSTN*, *IL6ST*) in our larger age-matched GSE151192 cohort (16 vs 5); none reached significance. We could not identify a deposited dataset for the original study (no accession in GEO, SRA or GSA, and no data-availability statement), so direct re-analysis was impossible. Uncorrected stromal compositional bias is therefore one plausible explanation for this reported subgroup difference, consistent with patterns across the datasets we re-analysed.

### Consistency with independent re-analysis (Front Genet, 2026, in press)

Our findings align with the independent donor-balanced-NMF reanalysis of GSE151192 (in press) [14], which likewise saw apparent between-group differences decay after adjustment (P3: −0.1198, *p* = 0.00216 → −0.0335, *p* = 0.378 after dissociation-response correction) and flagged the anatomical sampling asymmetry (cervical-stump controls vs prolapsed-wall cases). Two studies, with different methods and programme definitions, converging on the same collapse supports a reproducible methodological phenomenon rather than a single-lab observation. Our work extends beyond dissociation-response correction with spatial, bulk-calibration and GTEx layers, and names the confounded quantity — stromal identity — whereas the earlier analysis adjusted for an NMF factor not identified biologically.

### What the MMP2hi programme is — and is not

Three boundary statements follow from the data, each a likely source of misreading. First, *MMP2* is not interchangeable with other MMPs: its preference for type IV and denatured collagen, and largely constitutive rather than inducible stromal expression, distinguish it from interstitial collagenases (*MMP1*, *MMP13*) and membrane-type MMPs. A programme anchored on *MMP2* marks a matrix-turnover and basement-membrane-remodelling capacity, not a generic proteolytic state; it should not be generalised to MMP-family activity. Second, the programme overlaps the *PI16⁺* universal fibroblast lineage [13]; *PI16* is itself a frozen marker, and a near-continuous *IL6ST*-high gradient within this lineage was retained as a supplementary observation rather than an independent programme. *MMP2*hi is best read as a functionally specialised sub-state of a broad conserved lineage — neither a separate lineage nor a disease-induced state. Third, the mechano-responsive label remains putative: it rests on transcriptomic correlation and the in-vitro stretch boundary, not on perturbation of a mechanotransduction pathway in this subpopulation; upstream regulators are undefined in the present data.

### Perspectives on the mechanical under-load hypothesis

The directional trend toward lower *MMP2*hi scores in paired prolapsed samples is qualitatively consistent with the under-loaded fibroblast hypothesis, and with in-vitro evidence that prolapsed-site fibroblasts produce less MMP-2 [2]. Critically, however, our primary conclusion does not rely on this directional trend: the programme showed no significant induction (*p* = 0.42), which argues against overload-driven up-regulation models for this programme.

### TGF-β/RhoA overload models: programme-level change vs intra-programme gene modulation

While ECM-remodelling signalling such as TGF-β/Smad and RhoA/ROCK [3] may act on individual ECM genes within fibroblasts — and our data do show intra-programme gene restructuring (collagens up, secreted modulators down) — these pathways do not drive global activation of the *MMP2*hi identity programme. Disease-associated remodelling occurs at the level of intra-programme gene modulation, not wholesale programme switching.

### In-vitro boundary condition: niche-dependent fibroblast identity locking

Our binary framework has a definable boundary condition validated on the newly reprocessed in-vitro tendon-derived stretch dataset (GSE150482; Still et al. [15]; 34,760 cells after QC). In native pelvic connective tissue, the identity programme remains stable despite disease and tissue-level load. Under isolated ex-vivo stretch, the *MMP2*hi-high fraction rose (+0.49; Figure 5A; Supplementary Figure S4), but the mean score shift was smaller than the concurrent identity-axis shift (raw Δ = +0.138 vs identity Δ = +0.150; r = 0.976); excess was −0.012. Even experimental perturbation in culture thus displaces cells along the shared identity axis rather than inducing independent programme activation — the first instance of this confounding structure arising from an experimental perturbation rather than observational cohorts (Figure 3). The in-vivo/in-vitro discrepancy points to niche-dependent identity enforcement: native tissue microenvironments lock basal identity, whereas dissociation and culture release this constraint and restore mechanical plasticity. Plasticity is therefore niche-dependent, with direct consequences for interpreting all ex-vivo mechanobiology. Stretch assays recapitulate only a subset of the in-vivo niche — planar substrates, defined serum, absent immune and endothelial partners — so the stretch displacement should be read as the framework boundary, not a model of pelvic-floor loading.

**Figure 5.**
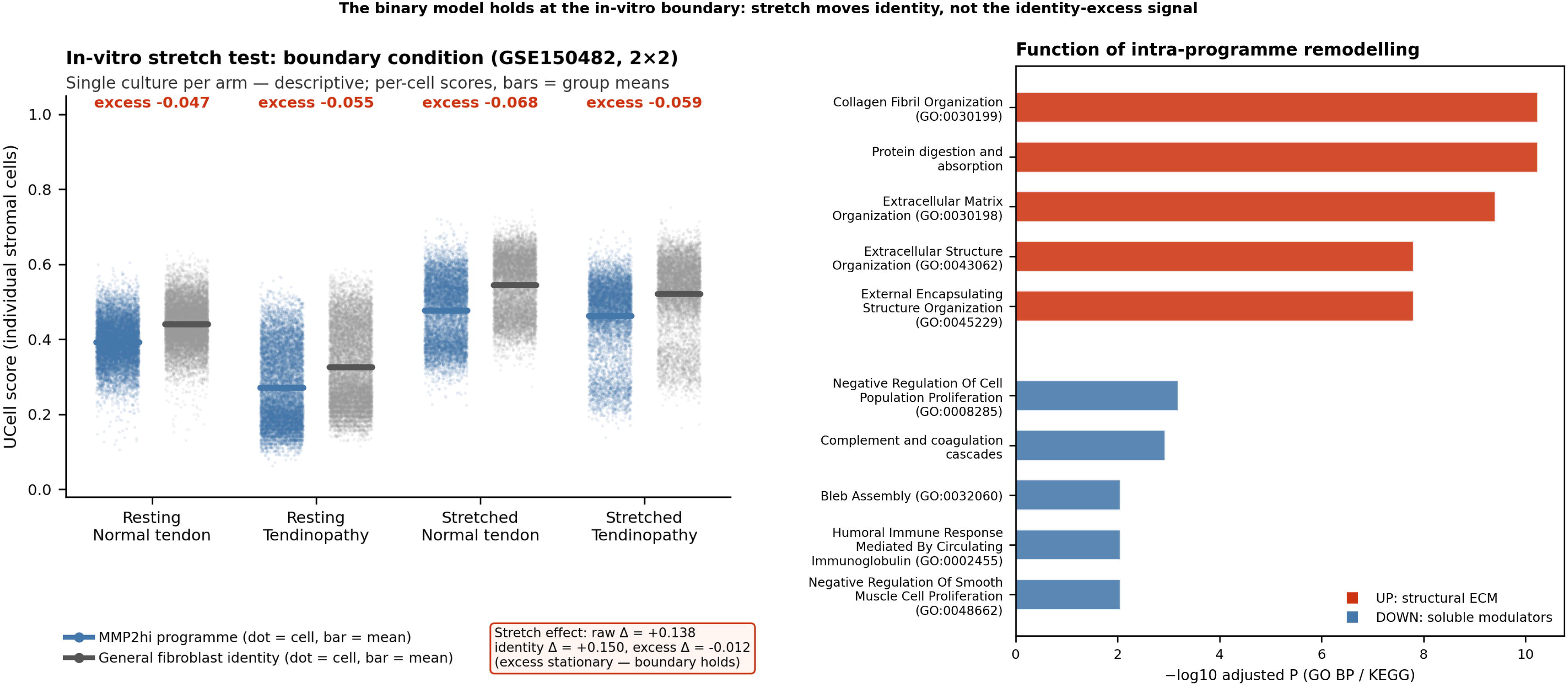
Stretch perturbation and intra-programme remodelling. (A) GSE150482 tendon-progenitor 2 × 2 design (resting/stretched × normal/tendinopathy; one culture per arm, descriptive): per-cell UCell dots, thick bars group means; MMP2hi and generic fibroblast-identity scores compared, per-condition identity-excess values annotated, and stretch-effect metrics summarised in the inset. (B) GO/KEGG enrichment (−log10 adjusted p) for the up-shifted structural-ECM and down-shifted soluble-modulator modules. Ex-vivo stretch moves cells along the identity axis, whereas POP pathology rewires programme contents on a stable identity backbone.

### Interpretation of GTEx cross-tissue bulk signature enrichment

In GTEx V8, elevated load-bearing *MMP2*hi scores were explained by fibroblast abundance (excess Δ = +0.029, *p* = 0.27), not load-specific adaptation [9,10]; bulk enrichment cannot be interpreted as tissue-specific activity without composition control — the broadest instance of the documented confounding. Although the tissue-level response was dominated by stromal content, the three-tier load stratification remains useful as a heuristic: it groups tissues by a biologically motivated, anatomy-reproducible variable and generates testable mechanobiological hypotheses (e.g., bladder and vaginal wall, both cyclically distended, should sit at the high end of any genuine load response). It is a hypothesis-generating frame, not a validated classification.

### Falsifiable predictions

The following quantitative predictions are derived from the frozen signature and observed effect sizes across our analysed datasets. These thresholds were fixed before examination of any independent new cohort, although the prediction framework was formulated after completion of our primary analyses; they therefore represent pre-specified, testable hypotheses rather than formally registered endpoints. Every prediction states the expected behaviour and the conditions under which the model would be falsified. Empirical reference values supporting each prediction are compiled in Table S1 and Table S2.

#### P1. Compositional invariance in native POP cohorts

In any independent native human POP biopsy cohort, after residualisation against global fibroblast identity-axis scores, the *MMP2*hi excess signal will fall within the pre-specified equivalence band (ε = 0.05). Falsified if robust, sustained excess divergence persists after donor-level compositional correction. Cross-disease supporting observations from Crohn’s stricturing disease and multi-donor dilated-cardiomyopathy myocardium are also documented in Table S1 and Table S2; both native fibrotic systems fell within the pre-specified equivalence band.

#### P2. Paired mechanical invariance within the same patient

For paired tissue samples collected from the same patient (prolapse-affected vs non-prolapse pelvic-floor tissue), the identity-excess difference for the *MMP2*hi programme should approximate zero. Falsified if at least 9 of 12 patient pairs demonstrate a unidirectional excess shift in the activation direction (sign-test *p* < 0.05). The suggestive bulk-microarray observation from GSE53868 is provided in Table S1; owing to its platform and sample size (n = 12), this result should be interpreted as observational rather than definitive.

#### P3. Cross-tissue abundance rule

Raw *MMP2*hi signature scores will correlate strongly with bulk fibroblast fraction across human tissues, whereas identity-excess should remain statistically flat. Falsified if a tissue group exhibits stable, replicable excess elevation that cannot be explained by underlying stromal cellular content. Supporting GTEx V8 cross-tissue results are summarised in Table S1.

#### P4. Perturbations only displace the identity axis in dissociated systems

In ex-vivo dissociated fibroblast-stretch experiments, raw *MMP2*hi shifts will tightly track the generic fibroblast identity axis, with identity-excess remaining near zero. Falsified if replicated, sustained excess elevation emerges across independent culture-perturbation experiments. Observations from the GSE150482 stretch dataset are listed in Table S1.

#### P5. Directional intra-programme remodelling

Within POP cohorts, the remodelling signature should consistently show up-regulation of collagen-related structural-ECM genes alongside down-regulation of soluble-signalling and immune-regulatory modules. Important caveat: remodelling direction is expected to be disease-specific rather than universal. The model is refined, not falsified, if other fibrotic diseases show opposing or intermediate intra-programme patterns while identity-excess stays within the ε = 0.05 band. Consistent with this expectation, Crohn’s stricturing disease exhibited opposite structural-ECM remodelling, while dilated-cardiomyopathy myocardium displayed a third distinct pattern; full metrics are available in Table S1 and Table S2.

Global model rejection criteria. The core binary framework would require fundamental revision if either of the following findings is robustly replicated: (i) sustained *MMP2*hi identity-excess in native patient-biopsy cohorts after rigorous donor-level stromal compositional adjustment; (ii) graded identity-programme excess that tracks in-vivo mechanical-load magnitude independent of stromal-cell fraction. All predictions carry the boundary condition validated on the tendon-progenitor stretch dataset (GSE150482): identity-programme stability applies specifically to intact native-tissue niches and does not constrain dissociated cultured fibroblasts, where niche dissociation releases identity-axis locking.

### Future perspectives

The constraint is a conserved regularity across human connective-tissue fibroblasts, but the upstream mechanisms maintaining basal identity remain open. We hypothesise that identity invariance is enforced by tissue-level niche cues — native 3D ECM architecture, cell–cell contacts and mechanical boundary conditions — consistent with our observation that dissociated progenitors escape niche confinement and show larger off-axis shifts under stretch. Validating this niche-locking model will require controlled 3D culture, decellularised scaffold and organoid systems recapitulating native mechanical microenvironments.

Methodologically, the frozen residualisation pipeline is packaged into a general-purpose stromal-signature de-confounding toolkit (Data and code availability). As a documented Python/R library, it could routinely separate abundance-driven identity-axis drift from genuine remodelling before fibroblast-signature interpretation in fibrosis and mechanobiology, resolving persistent contradictory findings across cohorts.

Clinically, the two-dimensional remodelling quadrant suggests a corrected index from UP29 structural-ECM and DN43 soluble-signalling modules. After identity-abundance calibration, such an index could serve as a biopsy-derived surrogate for stratification and response monitoring in POP, cardiomyopathy and fibro-stricturing GI disease; realisation will require longitudinal biopsy cohorts with matched outcomes. All validations here rest on independent public transcriptomic cohorts; prospective protocol-specified cohorts with complete clinical annotation are the necessary next step and future work.

Finally, the present cross-disease validation covers pelvic, myocardial and gastrointestinal fibrosis. Further expansion of the identity-excess reference map to additional fibrotic conditions — including rotator cuff degeneration, peritoneal fibrosis and carpal tunnel fibrosis — will define the boundary conditions of this constraint and identify exceptions that refine the model.

## Limitations

1. All analyses re-use publicly deposited datasets; no primary tissue collection or prospective cohort was performed, so findings are not validated in newly recruited patients.
2. Controls in GSE151192 derive from the post-hysterectomy cervical stump whereas cases derive from the prolapsed anterior wall. This anatomical asymmetry means that the unadjusted between-group difference overstates any disease effect; adjustment for stromal composition was therefore applied before inference.
3. GTEx bulk tissue cannot separate fibroblast-specific from other cell-type expression; the GTEx analysis is consequently restricted to a composition-controlled cross-tissue reference rather than a fibroblast-specific claim.
4. No public case-control POP spatial transcriptomics cohort was available, and several candidate spatial samples lacked complete coordinate files. Spatial analysis therefore served as internal signature-quality control. Spatial co-localisation should be treated as preliminary until full spatial packages are validated.
5. No new perturbation experiments were performed; the only experimental perturbation evidence is the re-analysed GSE150482 stretch dataset, and its conclusions are bounded accordingly. No mechanotransduction pathway was manipulated within this subpopulation.
6. GSE53868 measures local tissue position within patients rather than POP vs healthy status, and with 12 pairs has limited power for small effects; it is interpreted as suggestive only.
7. Cross-disease coverage is uneven in donor depth: Crohn’s stricturing disease is a single donor across three regions, and the DCM control arm a single non-failing donor (two libraries) against five failing donors. Cell-level statistics in both are pseudo-replicated, so conclusions rest on effect sizes and donor-level patterns rather than significance tests. Osteoarthritis and systemic-sclerosis matrices were not retained locally and await dedicated compositional-corrected cohorts.
8. GSE150482 uses cultured stromal cells under isolated mechanical load (a single culture per arm in the deposited matrices, not separable biological replicates). Dissociation remodels niche constraints, and replicates are culture-level rather than independent patient biopsies. This dataset therefore defines the framework boundary and cannot be extrapolated to in-vivo POP pathology.
9. Detection power is scale-specific. The 99% power result (δ ≥ 0.05) applies to the bulk GTEx z-score scale; on the UCell rank scale, uniform multiplicative shifts saturate rank-based scoring, frozen q75 thresholds lose calibration below ∼50% read retention, and the donor-permutation detection floor is Δfrac ≈ 0.035. The pooled adaptive threshold therefore constrains deviation from the identity axis, not absolute expression change.
10. TOST at ε = 0.05 requires independent donor-level replicates. Crohn’s disease and the stretch dataset lack adequate units, so confidence intervals and TOST are not estimable and both are reported descriptively; GSE151192 equivalence remains marginal (p = 0.053) with five control donors.
11. Clinical covariates including age, sex, disease duration, prior surgical or medical treatment, and menopausal status were incompletely available across analysed cohorts and could not be incorporated into adjustment models; patient-level confounding therefore cannot be fully excluded.
12. Sex composition is intrinsically imbalanced across datasets. The POP cohort contains exclusively female pelvic-floor tissue, while joint, tendon and myocardial cohorts include participants of both sexes; sex-stratified subgroup analysis was not performed.
13. Fibroblast annotations were inherited from source publications rather than re-derived, and tissue-dissociation protocols differed across studies, which may bias fibroblast transcript capture independently of disease state.
14. The POP remodelling modules (UP29 structural-ECM, DN43 soluble-signalling) were defined from nominal bulk differential expression at n = 3 per group; no individual gene reached FDR-corrected significance (all ten displayed genes q ≥ 0.98). Gene-level contrasts in small-n designs are method-dependent and prone to false discoveries [16,17], count data were treated as compositional throughout [8], and the sum-z = 0 artefact documented in Results 3 further motivated the rank-based scoring adopted here [18]. Module-level remodelling results are hypothesis-generating rather than confirmatory.
15. The signature was derived from scRNA-seq, and its transferability to bulk transcriptomic or proteomic platforms remains unvalidated. Set size was fixed at K = 100 by design without a systematic sweep over k, and the ranking-depth tiers (maxRank 500/1500/3000) are the only parameter-sensitivity axis tested.
16. Several included systems represent post-traumatic or injury-adjacent fibrosis, so injury-repair signalling cannot be fully separated from chronic mechanical-load signalling in the present panel.
17. Compartment assignment used argmax over discovery-cohort signatures rather than re-clustering of each external dataset, and αSMA⁺ myofibroblasts were not separated as an independent compartment; a myofibroblast-shifted state would therefore be scored within MMP2hi. Annotation boundaries are consequently pipeline-dependent.
18. Scoring was restricted to annotated fibroblasts; mechano-responsive programmes in mural cells, pericytes, endothelial cells and other stromal populations of the load-bearing niche were not evaluated.
19. Fibrosis severity was heterogeneous within disease cohorts (POP stage, Kellgren-Lawrence grade, hepatic stage) and could not be stratified uniformly because staging metadata are inconsistent across source studies. The analyses are static snapshots and cannot resolve the temporal progression of fibroblast state transitions, which would require longitudinal sampling or in-vivo time-series models.
20. Linear residual correction assumes linear covariation between fibroblast proportion and programme score; residual non-linear confounding cannot be ruled out. The three-tier mechanical stratification is likewise a discrete approximation of a continuous tissue-stiffness spectrum.
21. Permutation p-values are granular at the resolution of the number of draws, and no cross-system multiplicity adjustment was applied across the six stratified validations; family-wise error inflation across systems is possible.
22. No ECM protein-level or biomechanical measurement was performed. Matrix composition, collagen cross-linking, fibril organisation and tissue stiffness were not quantified, so statements about matrix output rest on transcriptomic proxies; the predicted dissociation between stable programme identity and altered ECM composition remains to be tested directly by proteomics, histology and mechanical testing of the same specimens.

## Conclusions

This work establishes a unified framework for interpreting fibroblast matrix-programme variation in load-bearing connective tissues. By dissecting composition-driven confounding across spatial-bin, single-cell, bulk and cross-tissue scales, we show MMP2hi is a constitutive stromal matrix-identity programme, not a state switched on or off by POP or altered in-vivo load. Against this backbone, POP drives coordinated intra-programme ECM remodelling — enhanced structural ECM assembly, reduced soluble paracrine signalling. Identity stability holds in intact native niches, whereas cultured fibroblasts can shift under ex-vivo stretch. Beyond pelvic-floor research, the core principle — resolve compositional effects before inferring programme-level state change — is a reusable guardrail for stromal-signature and ECM studies in fibrosis, tendon biology and mechanomedicine. A substantial fraction of reported mechanical-activation signals are compositional artefacts; after de-confounding, smaller, directionally consistent matrix-programme remodelling remains.

## Methods

### Ethics and data use

All re-analysed human transcriptomic datasets were originally generated under ethical-committee approval and informed-consent procedures at the respective source study sites. The present work is a secondary analysis of de-identified, publicly available data (the GEO series listed in Table 1 and the GTEx V8 release); no new human material was collected, no participant was re-contacted, no identifiable private information was accessed, and no intervention was performed, so no new ethics approval was required. Each dataset is re-analysed under the data-use policy of its originating study, and no controlled-access data were used.

**Table 1.** Dataset inventory: accession, assay platform, design, sample size, analytical purpose and figure cross-reference for all twelve public datasets. Sample-level metadata and inclusion/exclusion rationales are detailed in Table S3.

### Dataset collection and preprocessing

Twelve public resources were analysed — eleven GEO series plus the GTEx V8 reference — organised into nine analytical modules (Table 1); each dataset is listed once below. (1) **GSE331133** [5] — postmenopausal vaginal wall, Visium-HD spatial (16 µm bins; 18,085-gene FFPE panel; two sections, 116k/120k bins) and matching scRNA-seq; used for signature discovery (programme frozen from the untreated donors), spatial quality control, and replication (11 donors with scRNA-seq: 5 untreated POP vs 6 topical-oestrogen-treated). (2) **GSE151192** — 16 POP vs 5 control vaginal-wall scRNA-seq, age-matched (55–86 vs 51–86); the decisive case-control cohort; downloaded per-sample as 10x mtx triplets (572 MB; all 21 samples checksum-verified). (3) **GSE250414** — uterosacral ligament scRNA-seq, 3 POP vs 1 control (descriptive use only). (4) **GSE347715** — vaginal-wall bulk RNA-seq processed FPKM matrix, 3 POP vs 3 controls. (5) **GSE53868** — within-patient paired Agilent 4×44K microarray, 12 patients × (prolapsed site, precervical non-prolapsed site). (6) Cross-tissue connective-tissue cohorts for presence validation: GSE145154 (dilated cardiomyopathy myocardium; upgraded in the final analysis set to a multi-donor cross-disease identity-excess test — CD45− ventricular fractions (LV/RV; infarct/non-infarct for the ischaemic donor) from six donors: one non-failing (N-1), two dilated-cardiomyopathy (DCM-2/3) and three ischaemic-cardiomyopathy (ICM-1/2/3); 12 libraries, 40,197 cells after QC, 8,674 stromal cells after argmax gating; CD45-positive and blood libraries excluded; frozen pipeline identical to GSE150482/GSE275145), GSE206919 (rhesus macaque myocardium), GSE280537 (ACL synovium), GSE216651 (OA/healthy synovium). (7) **GSE150482** — in-vitro tendon-progenitor stretch perturbation (2×2: resting/stretched × normal/tendinopathy; 34,760 cells after QC), used for the binary-model boundary stress test. (8) **GSE275145** — Crohn’s stricturing disease, single donor profiled across strictured mesentery (7,169 cells after QC), adjacent bowel wall (918) and normal mesentery (2,357); 3,804 stromal cells after argmax gating; analysed with the identical frozen pipeline as GSE150482 for the cross-disease identity-excess test. (9) **GTEx V8** gene median TPM matrix (54 tissues; 6.6 MB). Per-sample 10x data were filtered (nGene ≥ 200, percent mito < 35%), log-normalised (CP10k, log1p) and analysed sample-by-sample before merging to bound memory. A per-needed-subset download strategy (GSM-level tar splitting, range pre-reads, chunked idempotent resumption) was used throughout; only matrices required for analysis were retrieved.

Candidate datasets were screened and excluded before the final panel was assembled based on pre-specified criteria: species mismatch, absence of an appropriate non-diseased comparator, incomplete GSM-level metadata for disease-status assignment, or fewer than three independent donors. Full exclusion rationale and control-matching status for each candidate dataset are documented in Table S3. The final panel was fixed before any external cohort was scored; datasets added during revision (GSE275145, GSE145154) were scored with the identical frozen signature and parameters and were never used to redefine the marker set or the equivalence bound.

### MMP2hi signature definition and generic fibroblast reference

The 100-gene ***MMP2*hi_FIB** programme was derived de novo from discovery scRNA-seq of GSE331133 POP donors (differential expression vs other stromal states, mural-cell exclusion) and **frozen** (pop_markers_frozen.json) before any validation analysis; 94–100 members were present per platform. Scoring used a self-implemented, rank-based **UCell** [19] (full-transcriptome ranking — genes were never pre-pruned before ranking — maxRank 500/1500/3000 as sensitivity tiers, main tier 1500; scorer concordance and random-signature benchmarks in Supplementary Figure S3). GSVA served only as a comparator [20]. Cells were gated as signature-high at the donor-pooled q75 threshold; group effects were tested at the donor level by label permutation. A generic fibroblast identity signature (80 genes) and four additional compartment signatures (epithelial, immune, endothelial, smooth-muscle) were constructed from the discovery cohort via per-gene z-score cross-compartment comparison (mean-based classification misassigned 91% of cells and was replaced). Negative controls were expression-and-detection-rate-matched random signatures (0.7–1.4× bands, 50–1000 draws per analysis).

#### Marker-set locking

Only genes significantly up-regulated in the *DCN*+ fibroblast cluster relative to the other stromal compartments entered the candidate pool; down-regulated transcripts were excluded, and genes with low and inconsistent detection across fibroblasts were filtered out before locking. Set size was fixed at K = 100 by design rather than by optimisation over k, because the parameter that proved consequential for scoring was ranking depth (maxRank), which was tested at 500/1500/3000. The list was frozen on 2026-11-21 (pop_markers_frozen.json) before any external cohort was scored, and no marker was added or removed after cross-cohort scores had been inspected. A 44-gene de-overlapped variant was generated as the set difference between the 100-gene *MMP2*hi signature and the 80-gene generic fibroblast signature (i.e., removing the 56 shared genes) for sensitivity testing, so that excess could be re-estimated on genes that are not themselves pan-fibroblast markers (Table S4).

#### Compartment assignment and cell filtering

In external cohorts, cells were assigned to one of five compartments (fibroblast, epithelial, immune, endothelial, smooth-muscle) by argmax over compartment signatures built from the discovery cohort, rather than by inheriting source-study labels; a mean-based classifier was evaluated first and rejected because it misassigned 91% of cells. Mural contamination was handled explicitly: *PDGFRB RGS5* double-positive cells (1.6% of the fibroblast cluster) were excluded before state assignment, and a mural-excluded re-lock changed 8 of 100 markers (Jaccard 0.85) without materially altering expression (*MMP2* mean 2.38 to 2.37). Signature scores were computed exclusively within fibroblast-assigned cells and never across all cells of a sample.

### Compositional correction and the identity-excess statistic

The confounder addressed throughout is cellular composition: a sample containing more fibroblasts yields a higher *MMP2*hi score even when every fibroblast is transcriptionally unchanged. Two estimators of the same quantity were used. At the signature level, identity-excess was defined as the difference between the *MMP2*hi score and the generic fibroblast identity score computed on the same unit of observation (donor mean, sequencing library, or tissue), so that variation shared with the identity axis is subtracted before any group contrast is formed. At the donor level in single-cell cohorts the same quantity was estimated as the residual of *MMP2*hi on fibroblast fraction across donors. Both operations are linear, and both assume that fibroblast content and programme score co-vary monotonically; residual non-linearity — for example saturation of the score at high stromal fraction — is not removed, and that assumption is stated as a limitation. De-overlapping the signature at the gene level is not a substitute for this adjustment: the genes that remain after removing pan-fibroblast markers are themselves abundance-linked.

Because identity-excess is a difference of two scores on a common scale, its null value is exactly zero and it is directly interpretable: a value inside the pre-specified band means the *MMP2*hi signal carries no information beyond stromal abundance, whereas a value outside it means the programme has moved off that axis. Reporting the raw and the excess estimate side by side for every system (Tables S1, S5) is therefore essential; the raw estimate alone is the quantity that has repeatedly been read as activation.

### Multi-scale confounding evaluation workflow

– Spatial (Visium-HD, 16 µm). Barcode-embedded row/col coordinates; 8-neighbour local-density CV; bivariate Moran’s I for *MMP2*hi × mechano-module and × smooth-muscle within stroma-conditioned bins; density residualisation (regression on log total UMI, residuals retained); unconditional randomisation and expression-matched random-signature controls.
– Single-cell. Donor-level cell-type-signature residualisation; permutation *p*-values across donors.
– Bulk / microarray. Sample-within rank-percentile scoring (selected after demonstrating that gene-wise z-scoring under the Σz = 0 constraint inflates small-n signature contrasts by ≈3 sd); direction-consistency counts against the whole-transcriptome background (binomial and Mann-Whitney tests).
– GTEx cross-tissue. 12 load-bearing vs 29 low-load tissues (remaining 13 excluded a priori) [9,10]; median-TPM z-scored per gene; primary statistic = identity-excess (*MMP2*hi − generic fibroblast); 1,000 random-signature nulls for both raw and excess statistics; rank-percentile sensitivity; anchor checks (immune top tissues, vagina rank, cultured-fibroblast rank). Assignment of each tissue to the load-bearing tier follows its established anatomical and functional role and is qualitative, not a measurement of tissue stiffness; it is therefore a discrete approximation of a continuous mechanical spectrum.

### Statistical analysis

Wilcoxon signed-rank for paired design; donor-level label permutation (n ≥ 1,000) for group comparisons; Cohen’s d for effect size; two-sided tests throughout; Spearman correlation for scorer concordance (UCell vs mean-based: cell-level ρ = 0.88–0.98 across three cohorts; donor-level fraction concordance ρ = 0.973 in GSE331133). Analysis code: stage42–48 (primary analyses) and stage61–65 (detection-power simulation, signature de-overlap sensitivity, dropout benchmarking and equivalence testing); all intermediate results retained as JSON artefacts. The complete dataset inventory is provided in Table 1. Permutation was always performed at the donor (or library) level — labels were permuted across independent biological units, never across cells — so that between-donor variance is preserved and cell-level pseudo-replication cannot generate significance; *p*-values are reported as (b + 1)/(n + 1) with 1,000–5,000 label draws per comparison. No donor was removed after quality control on the basis of its signature value: every QC-passing donor entered the permutation and TOST analyses. The six biological systems are pre-specified stratified validations of one constraint rather than an unrestricted screen, so each system is inferred from its own permutation or TOST and no cross-system multiplicity adjustment is applied; family-wise inflation across six systems remains possible and is stated as a limitation.

#### Detection-power simulation

To quantify the sensitivity of the excess statistic, pre-specified spike-in simulations were run on the GTEx V8 matrix (54 tissues × 54,592 genes; frozen scoring parameters, no re-estimation). A 44-gene orthogonal signature (the de-overlapped *MMP2*hi subset) was injected into randomly assigned tissues with multiplicative shift δ {0, 0.02, 0.05, 0.10, 0.20, 0.40} over 200 rounds per dose; tissue-label permutation (1,000 draws) provided the *p*-value. Detection power was 0.99 at δ = 0.05 and 1.00 at δ ≥ 0.10 with a false-positive rate of 0.065 at δ = 0 (pre-specified thresholds ≥ 0.50 and ≥ 0.80: both met). Non-fibroblast control signatures (immune, epithelial, smooth muscle) were detected at +0.40 to +0.51 at δ = 0.20, confirming the statistic does not uniformly null all signatures; injecting the full 100-gene signature showed that 71% of the injected shift is absorbed by the identity axis (Supplementary Figure S7). A complementary single-cell dropout benchmark (GSE151192-derived matrices, binomial read-thinning q = 1.0–0.1) is reported in the Limitations and Supplementary Figure S8.

#### Equivalence testing

Equivalence to zero was assessed by two one-sided tests (TOST) against a pre-specified bound ε = 0.05, fixed before the equivalence analyses were run at approximately 1.7× the ±0.03 dynamic-range band observed across the five non-microarray systems (leaving ∼40% margin); ε is a declared boundary, not derived from the same data used for inference; it was further pre-specified as the smallest identity-excess magnitude that would constitute biologically meaningful off-axis programme remodelling for this signature (a smallest effect size of interest set before any test statistic was examined). Uncertainty is reported as 95% confidence intervals by bias-corrected and accelerated (BCa) bootstrap (GSE151192 donor-level, 5,000 resamples), a paired t interval on the twelve within-patient excess values (GSE53868, df = 11), or Welch t (GTEx 12 vs 29 tissue-level differences; DCM 4 vs 2 library-level values, donors nested within condition, ICM libraries reported separately as sensitivity). Systems without independent donor-level replicates (Crohn: single donor, three regions; in-vitro stretch: 2 vs 2 conditions) were declared not estimable a priori and are reported descriptively only (Table S2). TOST implementation followed established equivalence-testing practice [21]. The bound is expressed on the UCell rank-score scale and is therefore scale-specific: it cannot be transplanted to AUCell, AddModuleScore or any other scoring metric without re-derivation. Both one-sided components are reported alongside the combined TOST p in Table S5, so that a non-equivalent result can be attributed to the lower or the upper bound.

Differential-expression caveat. Gene-level differential-expression results in this manuscript are reported descriptively only. Small-n designs (n = 3 per group in the bulk POP cohort; cell-level contrasts in single-cell cohorts) are method-dependent and prone to false discoveries [16,17]; accordingly, no confirmatory claim in this work rests on individual gene-level significance, and all confirmatory statistics are signature-level, donor-level statistics.

#### Two definitions of identity-excess reported for DCM

The primary cell-pool-weighted estimate is +0.025 (headline +0.0252). The library-level Welch contrast (+0.029; 95% CI +0.013 to +0.045; TOST *p* = 0.011) treats each sequencing library as the unit of observation, with donors nested within condition and cell pools contributing proportionally to donor-level aggregates. The secondary per-donor absolute excess is computed at donor aggregation level without library weighting; all six donors yielded negative per-donor absolute excess values. The two metrics differ in weighting structure and degrees of freedom and should not be conflated.

Two statistics reported for GSE53868. For the paired microarray cohort, two separate statistics are presented: (1) the Wilcoxon signed-rank test on the 12 per-pair identity-excess values (identity-excess −0.070, *p* = 0.021); and (2) the residual-regression estimate (−0.064, *p* = 0.052). The Wilcoxon-based estimate is designated primary by a pre-specified interpretation rule. Given its bulk-microarray platform and limited sample size (n = 12), results from GSE53868 should be interpreted as suggestive observational evidence only. The observed effect direction is opposite to programme activation.

### Visualisation

Figures were generated with Matplotlib from the JSON result artefacts; every figure was iteratively inspected for label collisions and truncation before acceptance.

## Author contributions (CRediT)

Conceptualization, S.L.; methodology, Z.W. and S.H.; software, J.M.; validation, S.L.; formal analysis, S.L.; investigation, S.L.; data curation, Z.W. and S.L.; writing — original draft preparation, S.L.; writing — review and editing, S.L. and B.L.; visualization, Z.W. and S.H.; supervision, S.H.; funding acquisition, S.L. and J.M.; project administration, S.H. All authors have read and agreed to the published version of the manuscript. (Abbreviations: S.L.: Suting Li; B.L.: Bingshu Li; Z.W.: Zhi Wang; J.M.: Jie Min; S.H.: Songming He.)

## Ethics statement

Ethical approval was not required for this secondary analysis of publicly available, de-identified data; the originating studies obtained ethical-committee approval and informed consent at their own sites, and each dataset is re-analysed under its source data-use policy (Methods, Ethics and data use).

## Acknowledgements

We thank the contributors and curators of the public data repositories used in this study (Gene Expression Omnibus and GTEx portal).

## Data and code availability

All analytical pipelines in this study were implemented with frozen, parameter-locked workflows to eliminate post-hoc methodological flexibility. No parameter tuning, threshold optimisation, or data-driven model adjustment was performed after initial pipeline definition. The full reproducible package — comprising unified stage-wise analysis scripts, frozen *MMP2*hi signature gene sets, identity-axis definition files, residualisation and excess-calculation functions, QC filtering criteria, and complete numerical result dumps for all six validated biological systems — has been deposited in a permanent open-access repository. All signature scoring strictly adopted full-transcriptome UCell ranking without pre-filtering gene subsets, applied identically across patient cohorts, spatial data, the cross-tissue reference, the ex-vivo perturbation system, and the cross-disease fibrosis datasets. Every quantitative result reported in this manuscript can be exactly reproduced using the archived workflow, including raw signature deltas, fibroblast identity-axis deltas, identity-excess values, subpopulation fraction shifts, and module-level remodelling statistics. No custom unpublished algorithms were used; all corrections and calculations are transparent, deterministic and fully scripted. A frozen manuscript reproducibility snapshot containing curated signature sets, permutation outputs, the complete file manifest and the hosted interactive version of Supplementary Figure S6 (manuscript v1.12 freeze) is archived at Zenodo under a permanent DOI (10.5281/zenodo.24487895). All custom analysis code implementing the identity-excess framework, signature scoring and the permutation-based equivalence test is archived on Zenodo (DOI: 10.5281/zenodo.24497247, toolkit v0.1.0-pre); the development version is hosted on GitHub (https://github.com/francishsm/identityexcess). The toolkit pre-release is for peer review; the application programming interface is not stable and will be updated for the final release upon manuscript acceptance. Raw sequencing datasets can be accessed via the GEO accession IDs listed in the manuscript. No recomputation was performed for any delivered artefact: the figures, tables and the interactive dashboard render exclusively pre-computed values from the frozen result dumps. The archive contains four component sets — (i) dataset curation metadata and QC filters, (ii) signature definitions and scoring code, (iii) the permutation-TOST workflow, and (iv) figure-generation scripts — together with all intermediate JSON result artefacts.

## Data accession list (public)

GSE331133, GSE151192, GSE250414, GSE347715, GSE53868, GSE150482, GSE145154, GSE275145, GSE206919, GSE280537, GSE216651, GTEx V8.

Note: the MMP2hi signature is derived de novo in this work (GSE331133 discovery cohort) and frozen prior to validation — it has no external original source to cite.

## Declaration of generative AI and AI-assisted technologies in the writing process

During the preparation of this work the authors used an AI-assisted writing tool for language editing, code scaffolding and figure layout. After using this tool, the authors reviewed and edited the content as needed and take full responsibility for the content of the publication.

---

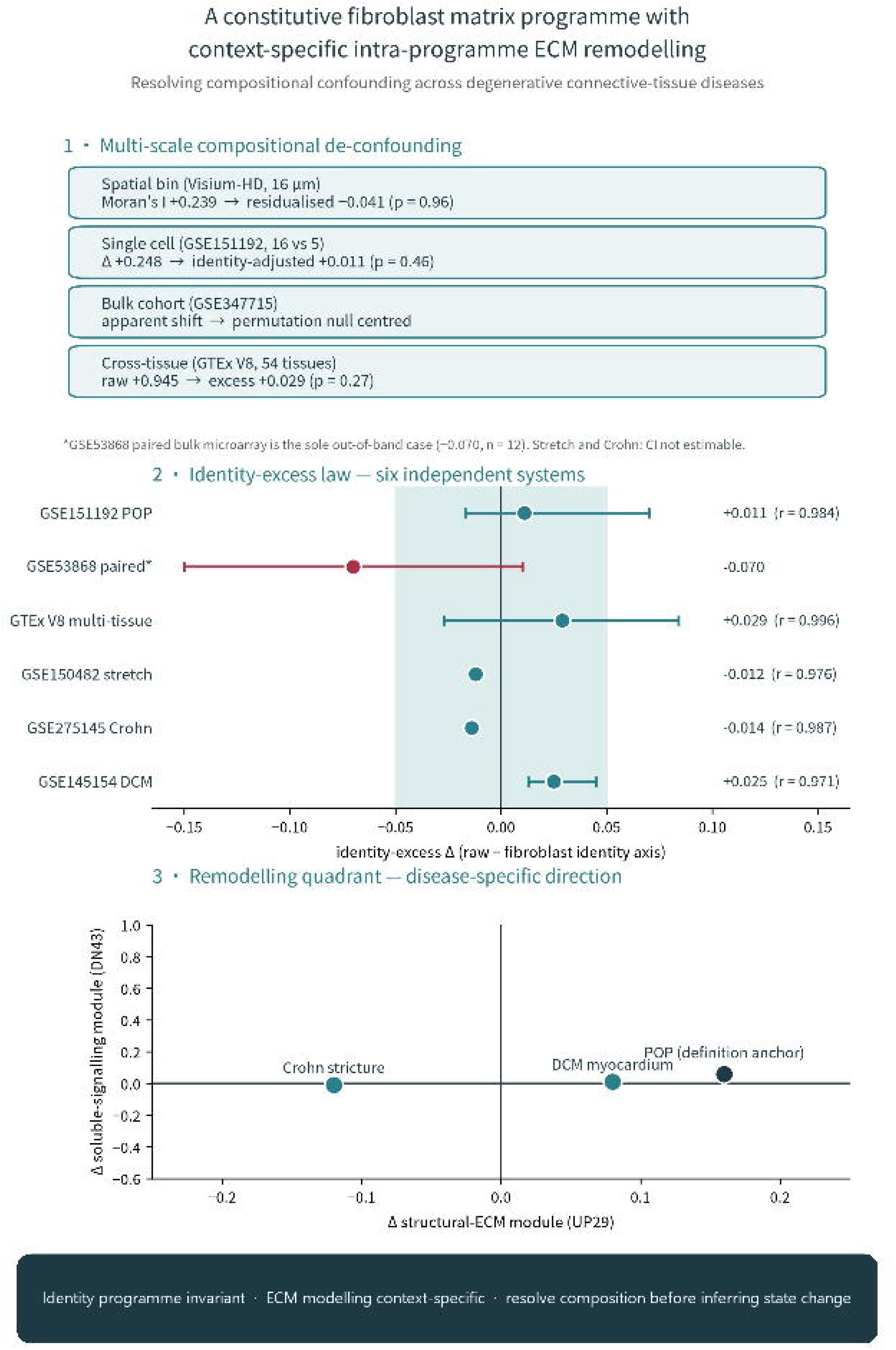

