## Supplementary figures and images for "Compositional de-confounding reveals a constitutive MMP2hi fibroblast matrix programme in load-bearing connective tissues with disease-specific intra-programme ECM remodelling"

### Figure S1

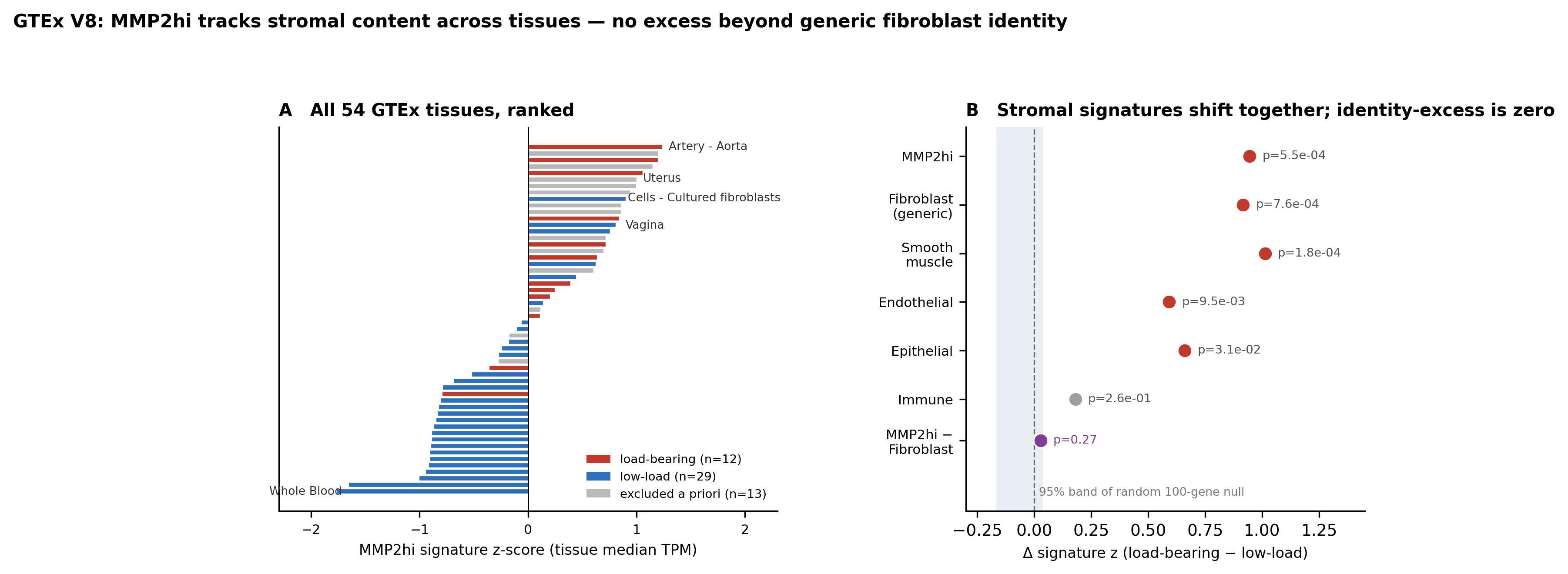

### Figure S2

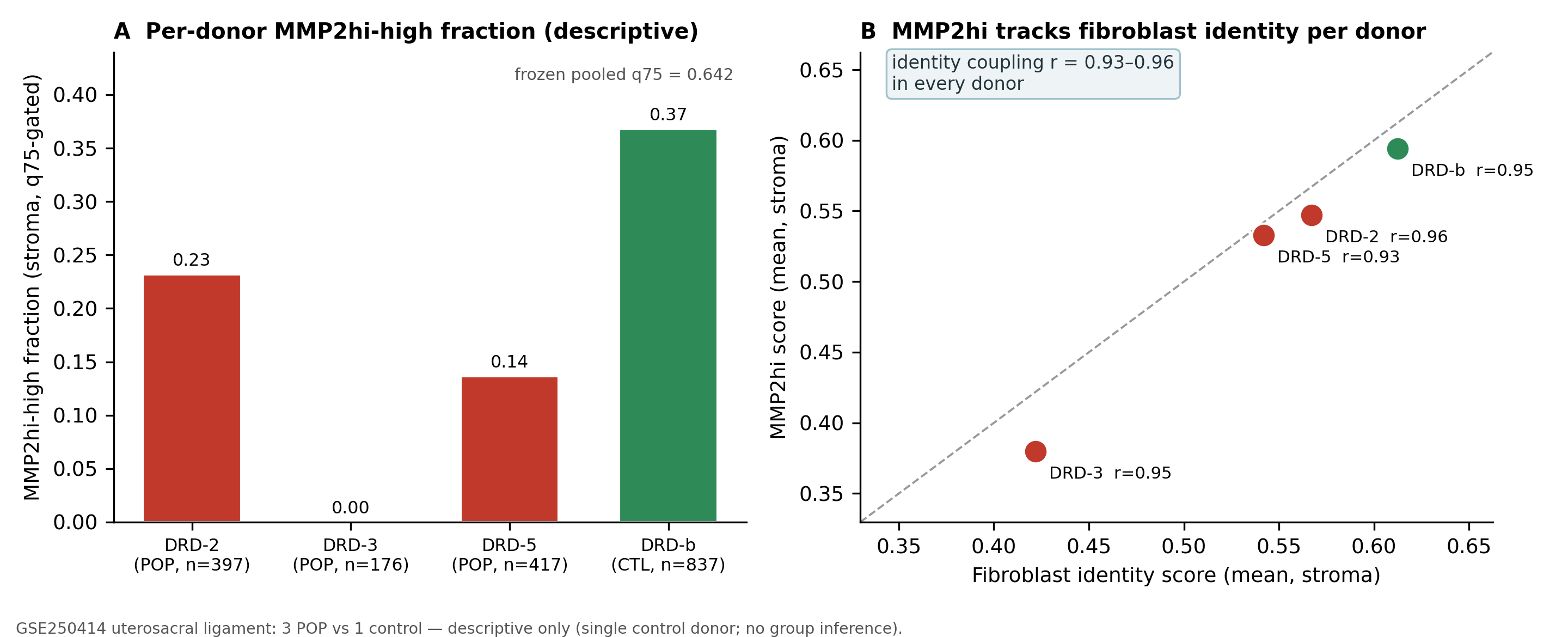

### Figure S3

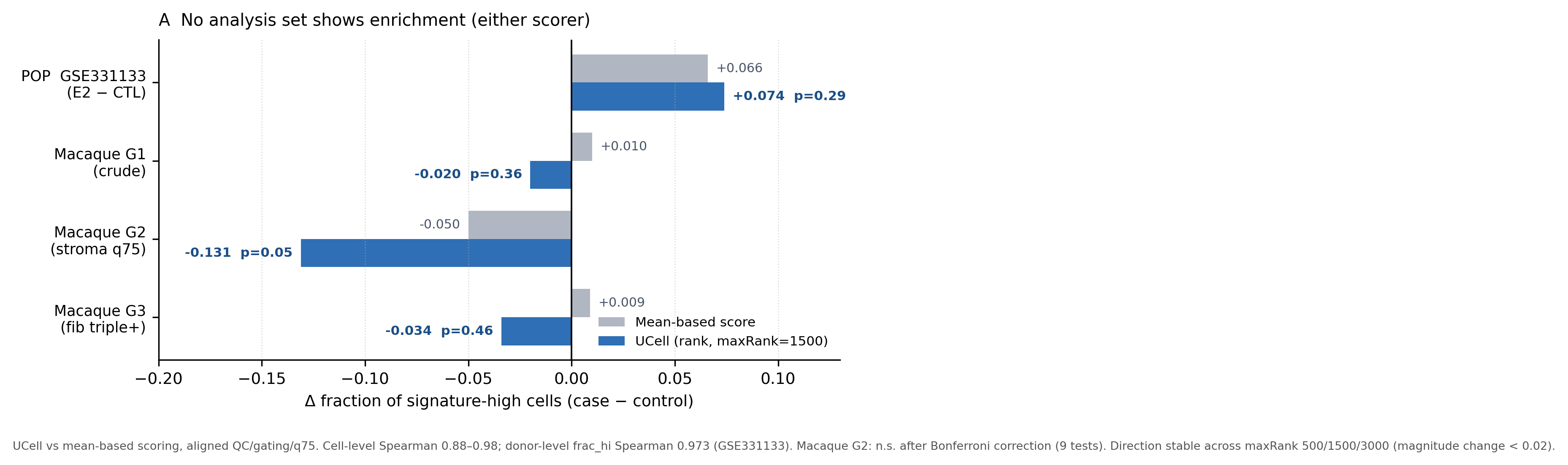

### Figure S4

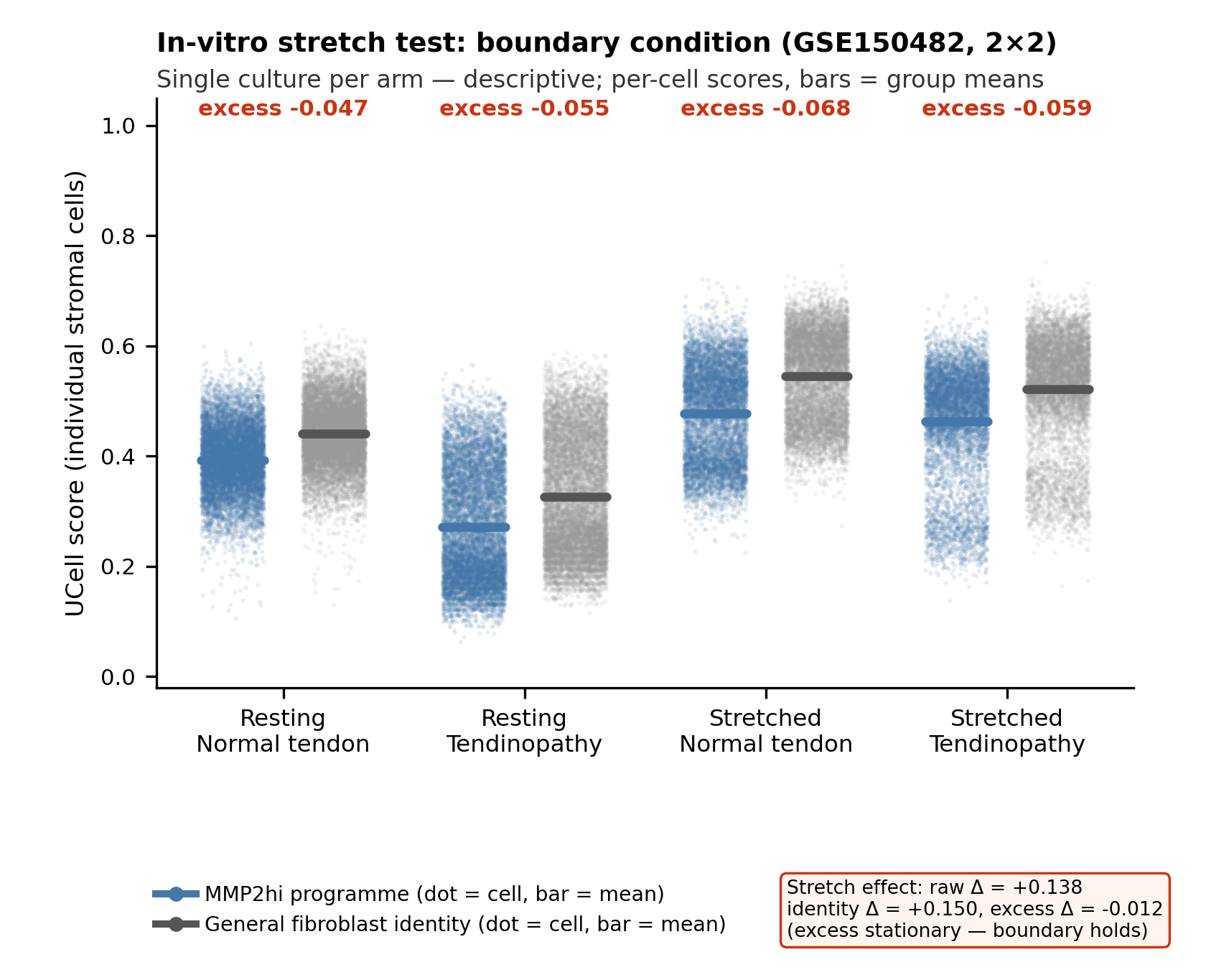

### Figure S5

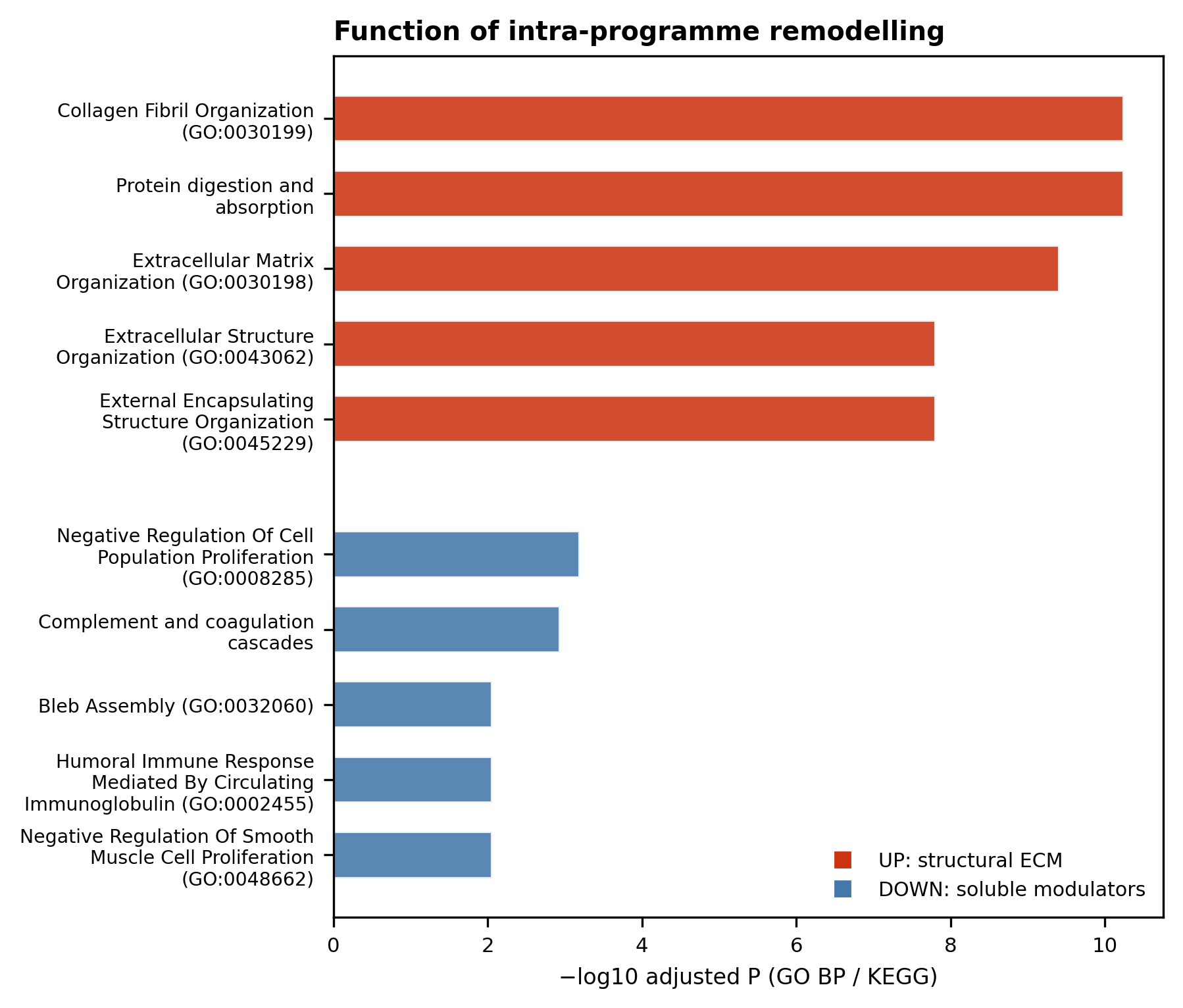

### Figure S6

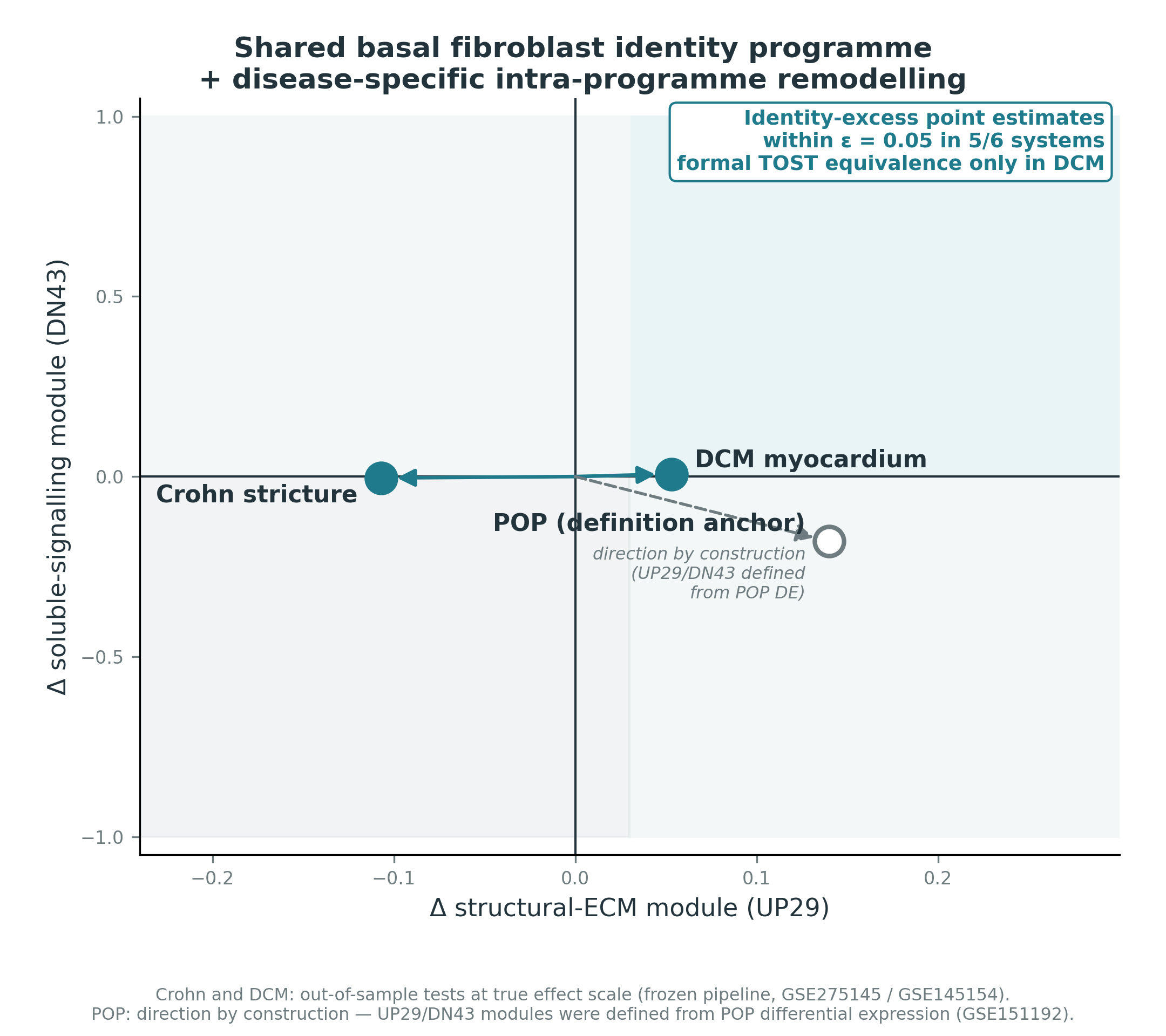

### Figure S7

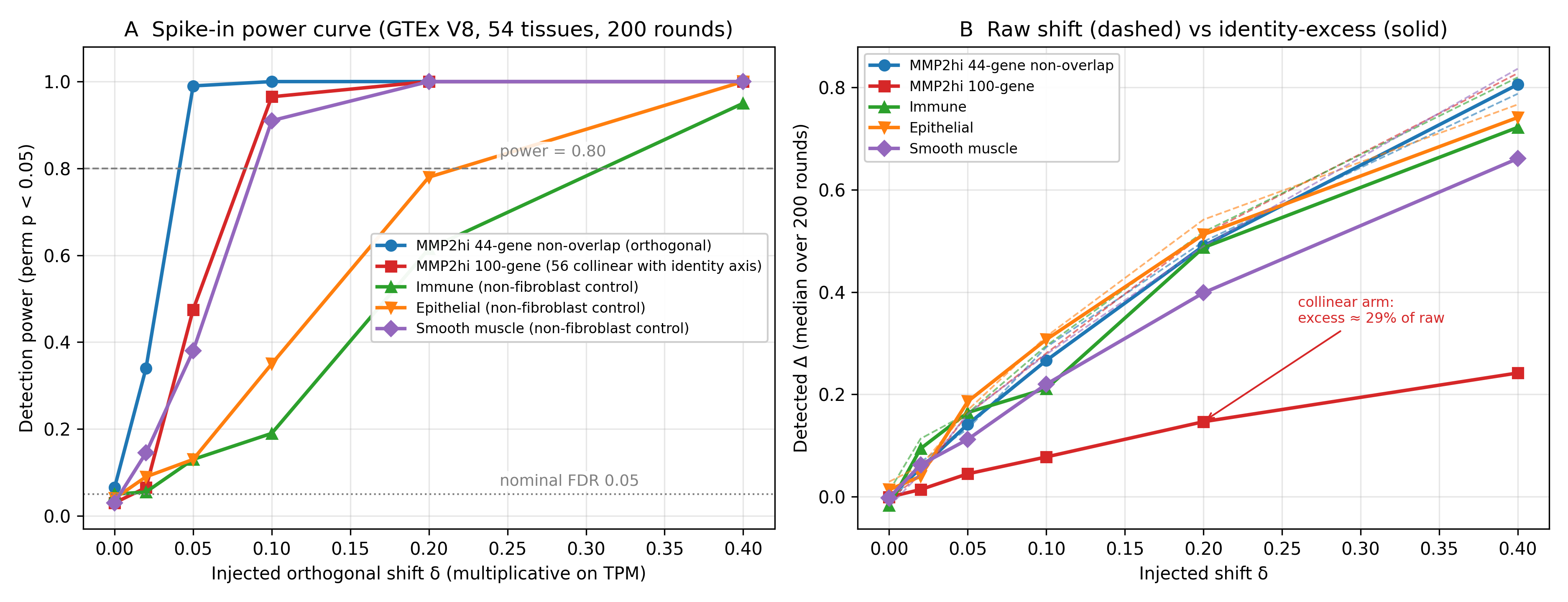
