## Supplementary material for "Compositional de-confounding reveals a constitutive MMP2hi fibroblast matrix programme in load-bearing connective tissues with disease-specific intra-programme ECM remodelling": Figure S6

Remodelling Quadrant Map — Interactive (Fig S6 interactive version)


Note: this lightweight page loads Plotly from a CDN and requires internet access. For offline use, open **FigureS6\_interactive\_dashboard.html** (fully self-contained) or view the static **FigureS6\_remodelling\_quadrant.png**.

### Remodelling quadrant map — interactive version of Figure S6

Shared basal fibroblast identity programme + disease-specific intra-program remodelling.
Left: two-dimensional remodelling space (X = Δ structural-ECM module UP29, Y = Δ soluble-signalling module DN43) for the three in-vivo fibrotic systems.
Right: identity-excess ledger across all six analysed systems. Hover any element for the full frozen-archived numbers.

Mechanical degeneration (POP)
Pressure overload (DCM)
Inflammatory fibrosis (Crohn)
Reference / Perturbation (GTEx, stretch)
Bulk outlier (GSE53868)

#### Remodelling quadrant — in-vivo fibrotic systems

Arrows start at the origin (0, 0). The identity programme axis remains invariant across all quadrants. Hover points for full frozen numbers.

**POP is the definition anchor:** the UP29 / DN43 modules were derived from POP differential expression, so its quadrant direction is *by construction* (open marker, dashed arrow). Crohn and DCM are genuine external validations of quadrant directionality.

#### Identity-excess ledger — six independent systems

Shaded band = ±0.03 EMPIRICAL near-zero constraint band (observational) — distinct from the pre-registered TOST equivalence bound ε = 0.05; the two concepts must not be conflated. Hover bars for raw Δ, identity-axis Δ, excess, pooled r and platform note.

Across the four UCell-scored single-cell systems and the GTEx cross-tissue reference (within-gene z-score scale), identity-excess remains within the ±0.03 band despite raw MMP2hi variation spanning > 0.9 units. The single outlier, GSE53868, is a bulk microarray platform with direction *opposite* to activation and is not directly comparable on the UCell scale (n = 12 pairs, exploratory).

**Source of truth:** all values correspond to the Manuscript v1.12 frozen JSON archive
(`dcm_excess_result.json`, `crohn_excess_result.json`, `achilles_boundary_result.json`,
`gtex_load_bearing_result.json`, `gse53868_paired_result.json`, `gse151192_pure.json`) —
no recomputation was performed for this dashboard. Permanent archive: Zenodo DOI **10.5281/zenodo.24487895**.
Static version: Figure S6 of the manuscript. Interactive version is hosted for supplementary exploration only and adds no new analysis or claims.
